# The role of GluN2 and GluN3A disulfide bonds in early trafficking of NMDA receptors

**DOI:** 10.64898/2026.12.21.775727

**Authors:** Petra Zahumenska, Seungha Lee, Jakub Netolicky, Marharyta Kolcheva, Anna Misiachna, Jovana Doderovic, Stepan Kortus, Marek Ladislav, Young Ho Suh, Martin Horak

## Abstract

*N*-methyl-D-aspartate receptors (NMDARs) are ionotropic glutamate receptors essential for excitatory neurotransmission. Previous studies have proposed that GluN subunits contain multiple disulfide bonds; however, their existence and role during early NMDAR trafficking from the endoplasmic reticulum (ER) have not been systematically examined. Using biochemical approaches, we confirmed four GluN2A and GluN2B disulfide bonds and three previously proposed GluN3A disulfide bonds, and identified two novel GluN3A-specific bonds, C185-C419 and C270-C330. Microscopy data from human embryonic kidney 293T (HEK293T) cells and cultured hippocampal neurons demonstrated that disruption of individual GluN2A, GluN2B, and GluN3A disulfide bonds led to varying degrees of reduced NMDAR surface delivery. Synchronized ER-release experiments further showed that GluN constructs with specific disulfide-bond mutations caused impaired early NMDAR trafficking. Electrophysiological analysis revealed disulfide bond- and GluN subunit-specific alterations in L-glutamate and/or glycine sensitivity of mutant NMDARs. Finally, overexpression of the wild-type GluN3A subunit decreased the proportion of mature dendritic spines, whereas GluN3A subunits lacking either of the two newly identified disulfide bonds did not. These findings highlight an important role for specific disulfide bonds within the GluN2A, GluN2B, and GluN3A subunits, directly informing our understanding of how known pathogenic variants that disrupt these bonds affect early NMDAR trafficking.

## Introduction

*N*-methyl-D-aspartate receptors (NMDARs) are critical mediators of excitatory neurotransmission and synaptic plasticity in the mammalian central nervous system (CNS). These receptors are heterotetrameric complexes composed of two obligatory GluN1 subunits paired with either two GluN2 (GluN2A-GluN2D) and/or GluN3 (GluN3A-GluN3B) subunits [1, 2]. Each GluN subunit contains four membrane domains (M1–M4), an extracellular amino-terminal domain (ATD), the S1 segment of the ligand-binding domain (LBD), an extracellular loop between M3 and M4 containing the S2 segment of the LBD, and an intracellular C-terminal domain (CTD) [1, 3]. Conventional GluN1/GluN2 NMDARs require simultaneous binding of an agonist, such as L-glutamate, to the GluN2 LBD and the co-agonist glycine to the GluN1 LBD for activation. In contrast, unconventional GluN1/GluN3 NMDARs are activated by glycine binding to the GluN3 LBD, whereas glycine binding to the GluN1 LBD promotes receptor desensitization [4, 5].

The biogenesis of NMDARs begins with the translation of GluN subunits in the rough endoplasmic reticulum (ER), where unassembled GluN1, GluN2, and GluN3 subunits can be retained due to the presence of ER retention signals [6–13]. Previous studies have proposed that the GluN1 subunit forms four disulfide bonds during ER processing: C79-C308, C420-C454, C436-C455, and C744-C798 [14–18]. Our recent study biochemically confirmed the presence of these four disulfide bonds in the GluN1 subunit and demonstrated their importance for early NMDAR trafficking [19]. Similarly, based on structural data and sequence homology with GluN1 and other GluN subunits, the GluN2A and GluN2B subunits are predicted to form four corresponding disulfide bonds at conserved cysteine residue pairs: C87-C320/C86-C321, C429-C455/C429-C456, C436-C456/C436-C457, and C745-C800/C746-C801 [15]. Direct experimental evidence for these predicted disulfide bonds in GluN2 subunits remains limited, as only selected cysteine residue pairs have been examined in detail. For example, in the GluN2A subunit, the ATD-localized C87-C320 pair has been implicated in the rapid component of redox modulation of NMDARs, whereas its disruption produces only modest changes in EC_50_ values for NMDA and glycine [14]. Later, Zhang *et al.* showed that mutating the C87 and C320 residues to alanine residues did not affect the surface expression of GluN1/GluN2A receptors in either HEK293 cells or hippocampal neurons, despite the contribution of these residues to disulfide-mediated ATD homodimerization of the GluN2A subunit [20]. In the GluN2B subunit, the corresponding ATD-localized C86-C321 pair was observed in the crystal structure of the isolated GluN2B ATD, where it links helix 1 to the hypervariable loop and was proposed to represent a conserved structural feature of ionotropic glutamate receptor ATDs [21]. However, the predicted GluN2 disulfide bonds have not yet been systematically examined in full-length NMDARs, and their role in early trafficking remains unclear.

Several disease-associated variants occur at cysteine residues predicted to participate in GluN2 disulfide bond formation. The *de novo* GluN2A-C436R variant, which replaces a cysteine residue predicted to pair with the C456 residue, has been associated with epilepsy and has previously been shown to severely reduce NMDAR expression and surface trafficking, resulting in little or no detectable function [22–24]. In GluN2B, the corresponding C436R variant has been associated with intellectual disability and epilepsy, whereas the C456Y variant has been associated with intellectual disability. Both variants affect cysteine residues within predicted disulfide bonds and markedly reduce NMDAR protein levels and forward trafficking [25]. Together, these observations suggested that cysteine residues involved in predicted GluN2 disulfide bonds are important for receptor folding and surface delivery.

Unlike GluN1 and GluN2 subunits, GluN3A and GluN3B subunits have previously been considered to contain only three disulfide bonds. This was based mainly on structural studies of isolated GluN3 LBDs, which identified two LBD-localized disulfide bonds, the C537-C575 and C543-C576 pairs in the GluN3A subunit and the corresponding C439-C475 and C445-C476 pairs in the GluN3B subunit [26], together with functional studies showing that the GluN3A C859-C913 bond acts as a redox-sensitive switch controlling glycine sensitivity and gating kinetics of GluN1/GluN3A receptors [27]. However, these studies did not systematically examine the presence of disulfide bonds in full-length GluN3 subunits and their roles in early NMDAR trafficking.

## Materials and Methods

### Molecular biology

DNA expression vectors encoding rat YFP-GluN1-1a (NP_058706.1), rat GluN1-4a (NP_001257539.1), rat GluN2A and GFP-GluN2A (NP_036705), rat GluN2B and GFP-GluN2B (NP_036706), rat GFP-GluN3A (NP_612555.1), human GluN2A (hGluN2A; NP_001127879.1), and human GluN2B (hGluN2B; NP_000825.2) were used in this study. Human YFP-GluN1-1a (YFP-hGluN1-1a) was generated from the rat YFP-GluN1-1a construct as described previously [28] by introducing four amino acid substitutions, N159S, R212K, I267L, and M415L. The ARIAD-GFP-GluN3A construct, consisting of the ARIAD sequence followed by rat GluN3A, was prepared by partial gene synthesis of the ARIAD sequence and the GluN3A signal peptide and subsequent cloning into the GFP-GluN3A pcDNA3 expression vector. The ARIAD-mNeonGreen-GluN1-1a construct, abbreviated ARIAD-GluN1-1a, was described previously [19, 29]. Site-directed amino acid substitutions were introduced using the QuikChange kit (Agilent Technologies; Cat# 200518), and the complete coding regions of the modified GluN subunits were verified by sequencing.

### HEK293T cells and primary hippocampal neurons

Human embryonic kidney 293T (HEK293T) cells (LGC Standards Sp. z.o.o.; ATCC® CRL-3216™; up to passage 10; RRID: CVCL_0063) were maintained in Opti-MEM I (Gibco, Thermo Fisher Scientific; Cat# 11058021) medium supplemented with 5% fetal bovine serum (FBS; Gibco, Thermo Fisher Scientific; Cat# A5256801). For electrophysiological recordings, cells grown in 24-well plates were transfected with 0.9 µg of total DNA in 50 µl Opti-MEM I, containing vectors encoding GFP (pQBI25; Takara), GluN1, and either GluN2 or GluN3A subunits at a 1:1:1 ratio, together with 0.9 µl PolyMag reagent (OZ Biosciences; Cat# PN31000). After 20 min on a magnetic plate, cells were trypsinized and replated in Opti-MEM I supplemented with 1% FBS, 2 mM MgCl_2_, and 3 mM kynurenic acid to minimize excitotoxicity. For microscopy, cells grown on coverslips in 12-well plates were transfected with 0.45 µg of total DNA in 50 µl Opti-MEM I using 1 µl Lipofectamine 2000 (Invitrogen, Thermo Fisher Scientific, Cat# 11668019). In these experiments, vectors encoding YFP-, GFP-, or mNeonGreen-tagged (h)GluN subunits were mixed with vectors encoding the corresponding untagged GluN subunit at a 1:2 ratio. For biochemical experiments, HEK293T cells were transfected using jetOPTIMUS reagent (Polyplus; Cat# 101000006).

All animal procedures followed the ARRIVE guidelines and the European Commission Council Directive 2010/63/EU. No specific ethical approval was required for tissue collection under institutional and national regulations. Pregnant Sprague-Dawley rats were deeply anesthetized with isoflurane and decapitated before embryo collection. Primary hippocampal cultures were prepared from embryonic day 18 (E18) Sprague-Dawley rats of both sexes. Hippocampi were dissected in chilled Earle’s balanced salt solution (EBSS; Gibco, Thermo Fisher Scientific; Cat# 14155063) supplemented with 10 mM HEPES (pH 7.4; Gibco, Thermo Fisher Scientific; Cat# 15630080) and 1% penicillin-streptomycin (Gibco, Thermo Fisher Scientific; Cat# 15140122) and then incubated for 20 min at 37°C in EBSS containing 10 mM HEPES and 10 units per ml papain (PDS kit; Worthington; Cat#PAP2/LK003178). After dissociation, cells were plated on poly-L-lysine-coated (Sigma-Aldrich; Cat# P9155) glass coverslips at 2 × 10,000 cells per cm^2^ in minimal essential medium (MEM; Gibco, Thermo Fisher Scientific; Cat# 51200038) supplemented with 10% heat-inactivated FBS, N-2 supplement (1×; Gibco, Thermo Fisher Scientific; Cat# 17502048), 1 mM sodium pyruvate (Gibco, Thermo Fisher Scientific; Cat# 11360070), 20 mM D-glucose (Sigma-Aldrich; Cat# G7021), 25 mM HEPES, and 1% penicillin-streptomycin. After 3 h, the plating medium was replaced with Neurobasal Plus medium containing 2% B-27 (Gibco, Thermo Fisher Scientific; Cat# A3653401) and 0.75% GlutaMAX (Thermo Fisher Scientific; Cat# 35050038), and approximately half of the medium was exchanged every 3-4 d. Hippocampal neurons were transfected on *in vitro* day 20 (DIV20) with DNA vectors encoding GluN subunits using Lipofectamine 2000.

### Biochemistry

Disulfide-bond formation in GluN2 and GluN3A subunits was analyzed using the N-ethylmaleimide-dithiothreitol-methoxypolyethylene glycol maleimide (NEM-DTT-PEG-mal) assay, modified from the previously described protocol [19]. This approach was used primarily to assess extracellular cysteine pairs predicted to form disulfide bonds, while taking into account that additional cysteine residues in intracellular regions may also contribute to PEG-mal-dependent mobility shifts after cell lysis. HEK293T cells were transfected with 1 µg of total DNA encoding the GluN1-4a subunit together with either GFP-GluN2 or GFP-GluN3A subunits at a 1:1 ratio. Cells were collected in TE buffer (50 mM Tris-HCl, pH 7.5, and 1 mM EDTA) supplemented with protease inhibitor cocktail (GenDEPOT; Cat# P3100-010), sonicated, and solubilized by adding SDS to a final concentration of 1%. Lysates were treated sequentially with 50 mM NEM, 50 mM DTT, and/or 5 mM PEG-mal, with each reaction carried out for 1 h at room temperature. Residual NEM or DTT was removed after the corresponding steps by methanol/chloroform/water precipitation (50:12.5:37.5, v/v/v). Protein pellets were resuspended in TE buffer containing 1% SDS, and reactions were stopped by adding 6× Laemmli buffer. Samples were resolved by 6% SDS-PAGE (acrylamide/bis-acrylamide, 29:1) and transferred onto PVDF membranes in buffer containing 25 mM Tris, 192 mM glycine, 0.05% SDS, and 10% methanol. PVDF membranes were blocked with 5% non-fat milk in TBS-T buffer (20 mM Tris-HCl, pH 7.5, 137 mM NaCl, 0.1% Tween-20) for 1 h at room temperature, washed three times with TBS-T, and incubated overnight at 4 with the following primary antibodies: rabbit anti-NR2A (1:2,000; Millipore; Cat# 04-901; RRID: AB_1163481), rabbit anti-NR2B (1:2,000; Sigma-Aldrich; Cat# M265; RRID: AB_260487), or rabbit anti-GluN3A (1:2,000; Millipore; Cat# 07-356; RRID: AB_2112620) antibodies. After primary antibody incubation, membranes were washed with TBS-T and incubated with HRP-conjugated secondary antibodies (1:5,000; Millipore; Cat# MAB201P; RRID: AB_827270) for 1 h at room temperature. Signals were detected using enhanced chemiluminescence (ECL) reagents (Thermo Scientific; Cat# 34580) and visualized on Fuji RX-N X-ray film. The films were developed using a standard film developer, scanned, and cropped using Adobe Photoshop. Uncropped western blot images, including molecular weight markers, are provided in the Supplementary Information (Fig. S1).

### Microscopy

Immunofluorescence labeling was performed 24 h after transfection in both HEK293T cells and hippocampal neurons. Primary and secondary antibodies were diluted in blocking solution consisting of PBS with 0.2% bovine serum albumin (BSA; w/v; Sigma-Aldrich; Cat# A9647). Cells were fixed for 7 min in PBS containing 4% paraformaldehyde (PFA; w/v; Sigma-Aldrich; Cat# P6148) and 4% sucrose (w/v; Sigma Aldrich; Cat# S1888), washed with PBS, and incubated in blocking solution. For surface labeling, non-permeabilized cells were incubated for 20 min with rabbit anti-GFP antibody (1:1,000; Millipore; Cat# AB3080P; RRID: AB_2630379), washed with blocking solution, and incubated for 20 min with goat anti-rabbit IgG conjugated to Alexa Fluor 555 (1:500; Invitrogen, Thermo Fisher Scientific; Cat# A-21428; RRID: AB_253584). Cells were then briefly fixed again for 3 min in 4% PFA. For total GFP labeling, cells were permeabilized for 5 min with 0.25% Triton X-100 (v/v; Sigma-Aldrich; Cat# X-100) in PBS, incubated for 1 h with mouse anti-GFP antibody (1:1,000; UC Davis/NIH NeuroMab Facility; Cat# N86/8; RRID: AB_2313651), and then incubated for 30 min with goat anti-mouse IgG conjugated to Alexa Fluor 488 (1:1,000; Invitrogen, Thermo Fisher Scientific; Cat# A-11001; RRID: AB_2534069). For experiments with ARIAD-GluN constructs, cells were pre-incubated with 1 µM ARIAD ligand (AL; D/D Solubilizer; Takara; Cat# 635054) for the indicated times, fixed with PFA, and surface-labeled using either the rabbit anti-GFP antibody described above or mouse anti-mNeonGreen antibody (1:500; ChromoTek; Cat# 32f6-100; RRID: AB_2827566). Surface-bound primary antibodies were detected with the corresponding Alexa Fluor 555-conjugated secondary antibodies, either goat anti-rabbit IgG described above or goat anti-mouse IgG (1:500; Invitrogen, Thermo Fisher Scientific; Cat# A-21422; RRID: AB_2535844). For mNeonGreen-tagged constructs, total fluorescence was detected directly from the intrinsic mNeonGreen signal without additional immunolabeling. For Golgi apparatus (GA) co-localization experiments, fixed cells were permeabilized as described above and labeled with mouse anti-GFP antibody together with rabbit anti-GM130 antibody (1:500; Sigma-Aldrich; Cat# G7295; RRID: AB_532244), followed by goat anti-mouse IgG conjugated to Alexa Fluor 488 and goat anti-rabbit IgG conjugated to Alexa Fluor 555 (1:1,000). Labeled cells were mounted with ProLong Diamond Antifade Mountant (Invitrogen, Thermo Fisher Scientific; Cat# P36970). Images were acquired using an Olympus SpinSR10 confocal microscope with a 60×/1.42 oil-immersion objective and analyzed in ImageJ 1.52N (National Institutes of Health; RRID: SCR_003070). In HEK293T cells, total and surface fluorescence intensities were measured over the entire transfected cell area. In hippocampal neurons, fluorescence was quantified in 10-15 distinct 15 µm segments of secondary or tertiary dendrites per neuron (n ≥ 8 neurons). Co-localization images were acquired using the SpinSR10 microscope in super-resolution mode, and co-localization was calculated as the ratio of GFP signal overlapping with GM130 signal to GFP signal outside the GM130-positive region.

Dendritic spine morphology was analyzed in primary hippocampal neurons fixed at DIV21, 48 h after transfection with cytoplasmic mCherry alone or together with wild-type (WT) GFP-GluN3A, GFP-GluN3A-C185S-C419S, or GFP-GluN3A-C270S-C330S subunits. The mCherry signal was visualized using rat anti-mCherry monoclonal antibody (1:500; Invitrogen; Cat# M11217; RRID: AB_2536611) followed by goat anti-rat IgG conjugated to Alexa Fluor 555 (1:1,000; Invitrogen, Thermo Fisher Scientific; Cat# A-21434; RRID: AB_141733). The GFP signal was enhanced using rabbit anti-GFP antibody and goat anti-rabbit IgG conjugated to Alexa Fluor 488 (1:1,000; Invitrogen, Thermo Fisher Scientific; Cat# A-11008; RRID: AB_143165). Images were acquired on an Olympus SpinSR10 microscope with a 60×/1.42 oil-immersion objective in super-resolution mode. For each condition, 15 dendrites from at least 10 neurons were analyzed. Spines were assigned to four morphological categories: mushroom, stubby, thin, or filopodia. Mushroom spines were defined by a head diameter of at least 0.4 µm and a head-to-neck ratio of at least 1:1. Stubby spines had a comparable head diameter but lacked a distinct neck and were directly attached to the dendrite. Thin spines had smaller but detectable heads, whereas filopodia lacked a visible head [30].

### Electrophysiology

Whole-cell patch-clamp recordings were performed 24-48 h after transfection. Cells were held at 60 mV using an Axopatch 200B amplifier (Molecular Devices; RRID: SCR_018866). A rapid perfusion system was used for solution exchange around the recorded cell, with complete exchange achieved within ∼15-20 ms. Currents were low-pass filtered at 2 kHz with an eight-pole Bessel filter, digitized at 5 kHz using a Digidata 1550 A/D converter, and acquired with pCLAMP software (Molecular Devices; RRID: SCR_011323). Borosilicate glass pipettes with a resistance of 3-6 MΩ were pulled using a P-1000 puller (Sutter Instruments). The intracellular solution contained (in mM): 120 gluconic acid, 15 CsCl, 10 BAPTA, 10 HEPES, 3 MgCl_2_, 1 CaCl_2_, and 2 Mg-ATP, adjusted to pH 7.2 with CsOH. The extracellular solution contained (in mM): 140 NaCl, 2.5 KCl, 1 CaCl_2_, 10 HEPES, and 0.01 EDTA, adjusted to pH 7.3 with NaOH. All recordings were performed at room temperature. Series resistance was monitored throughout each recording and compensated by at least 80%; cells with series resistance >10 MΩ were excluded. CGP-78608 (100 µM; Tocris) was prepared in dimethyl sulfoxide (DMSO), and MK-801 (100 µM; Tocris) was prepared in water. Stock aliquots were stored at −20 °C and diluted into extracellular solution immediately before use.

Concentration–response relationships for L-glutamate and glycine were fitted with the Hill equation:

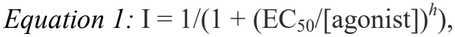

where EC_50_ is the agonist concentration producing a half-maximal response, [agonist] is the applied agonist concentration, and *h* is the apparent Hill coefficient.

The time course of MK-801 block (reported as τ_on-MK-801_) and desensitization of GluN1/GluN3A receptors was fitted with a biexponential function. In each case, the weighted time constant (τ_w_) was calculated as:

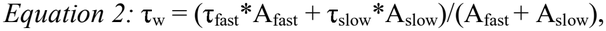

where τ_fast_ and τ_slow_ are the time constants, and A_fast_ and A_slow_ are the amplitudes of the fast and slow components, respectively.

Open probability (P_o_) was estimated from the onset kinetics of block by 1 µM MK-801 as described previously [31]. The onset of MK-801 block was fitted with a simplified kinetic scheme that omitted the ligand-binding step, and data fitting was performed using Gepasi software [32–34]:

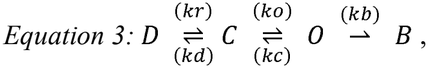

where *D* is the desensitized state, *C* is the fully liganded, closed state, O is the open state, and B is the MK-801-blocked state. The extent of desensitization (D) and kinetic constants for desensitization (k_d_) and resensitization (k_r_) were defined as:

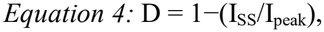

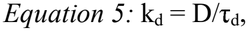

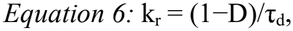

where I_peak_ is the peak current, I_SS_ is the steady-state current, and τ_d_ is the desensitization time constant obtained from a monoexponential fit. The closing rate constant k_c_ was fixed at 250 s^-1^, based on previous estimates [35], whereas the opening rate constant k_o_ was treated as a free parameter. Based on established studies [36–38], the MK-801 blocking rate (k_b_) was fixed at 25 µM^−1^ s^−1^. The binding of MK-801 was considered irreversible within the experimental timeframe. Microscopic Po was calculated as:

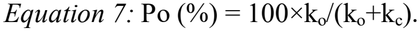

### Statistics

Data are presented as mean ± SEM unless stated otherwise. Statistical analyses were performed using Matlab 2024a (RRID: SCR_001622) and SigmaPlot (RRID: SCR_003210). A *p*-value < 0.050 was considered statistically significant. Where applicable, normality was assessed using the Shapiro–Wilk test on raw data. Parametric tests were used when the normality assumption was met; otherwise, the corresponding non-parametric tests were applied. The specific statistical test used for each dataset, together with the results of normality testing, test statistics, degrees of freedom, and post hoc comparisons, is provided in the corresponding figure and table legends, while exact p-values and additional statistical details are provided in the Supplementary Tables.

For microscopy-based surface-expression and co-localization analyses, individual-cell or individual-dendritic-segment values were used for statistical testing. Data were first filtered according to predefined image-quality criteria, including cell or segment area, total fluorescence intensity, and saturated-pixel count. Outliers were identified separately for each experiment and condition using Matlab’s median-based ‘*isoutlier*’ method and excluded when present. Surface-to-total fluorescence ratios were then normalized to the mean value of the corresponding WT/control condition within each experiment.

For ARIAD-based trafficking experiments, statistical analyses were conducted to evaluate the effects of mutation and AL treatment. Where appropriate, comparisons were performed between mutant constructs and the corresponding WT construct under +AL conditions and between +AL and −AL conditions within each construct. Analyses were performed on normalized individual-cell or individual-segment values.

For dendritic spine morphology analyses, the proportions of individual spine classes were compared among experimental groups.

For electrophysiological analyses, parametric tests were performed using summary statistics (mean, SEM, and *n*), whereas non-parametric tests were performed using raw data. For electrophysiological recordings, *n* represents the number of recorded cells.

Linear relationships between surface expression and electrophysiological parameters were evaluated by robust linear regression using Matlab’s ‘*robustfit*’ function. Data points with residuals greater than or equal to two median absolute deviations were classified as outliers in the regression analysis. The coefficient of determination (*R*²) was used to describe goodness of fit, and 95% confidence intervals were calculated using the predint function with the functional option. Pearson correlation coefficients (*r*) and corresponding *p*-values were calculated using Matlab’s corr function. Both *r* and *R*² values are reported.

## Results

### The GluN2A subunit contains four extracellular disulfide bonds required for efficient NMDAR surface delivery

We first aimed to experimentally validate the presence of predicted disulfide bonds in the extracellular region of the GluN2A subunit. The GluN2A subunit contains 11 extracellular cysteine residues, eight of which are predicted to form four disulfide bonds (Fig. 1A) [20]. To assess whether the predicted extracellular cysteine pairs form disulfide bonds, we generated two GFP-GluN2A constructs: GFP-GluN2A-11C8S, in which the eight cysteine residues predicted to form extracellular disulfide bonds were substituted with serine residues, and GFP-GluN2A-11C11S, in which all extracellular cysteine residues were replaced with serine residues (Fig. 1B). HEK293T cells co-expressing GluN1-4a and WT or mutated GFP-GluN2A subunits were subjected to the NEM-DTT-PEG-mal assay. In this approach, NEM first blocks free thiols, whereas oxidized cysteines within preformed disulfide bonds remain intact. Subsequent DTT treatment reduces these disulfide bonds and exposes additional free thiols, which are then labeled with PEG-mal (Fig. 1C). SDS-PAGE followed by western blot analysis revealed that the WT GFP-GluN2A subunit contains both free cysteine residues and disulfide-bond-forming cysteine residues.

**Figure 1.**
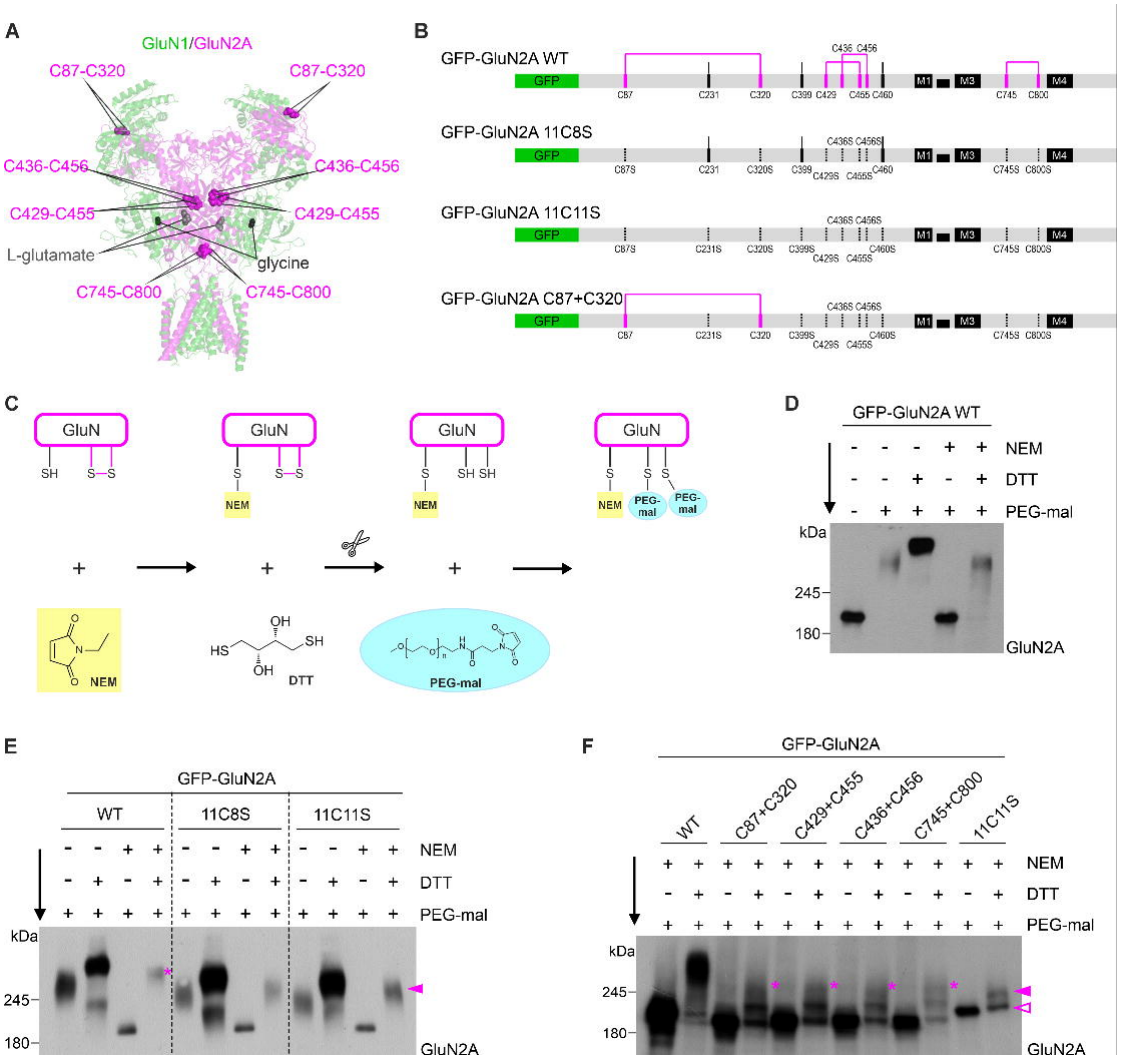
Four disulfide bonds are formed within the GluN2A subunit. (A) The structural model of the NMDAR, composed of GluN1 (green) and GluN2A (magenta) subunits (PDB: 7EU7), shown with L-glutamate and glycine molecules bound within the ligand-binding domains. Cysteine residues predicted to form GluN2A disulfide bonds are labeled in magenta. (B) Schematic representation of the WT GFP-GluN2A subunit and cysteine-to-serine GFP-GluN2A constructs designed to disrupt individual disulfide bonds. The positions of extracellular cysteine residues are indicated, with each predicted disulfide bond shown by a solid color-matched line and substituted cysteine residues marked by dashed lines. (C) Schematic overview of the N-ethylmaleimide-dithiothreitol-methoxypolyethylene glycol maleimide (NEM-DTT-PEG-mal) assay used to analyze disulfide-bond formation. After cell lysis, free thiols were blocked with NEM, preformed disulfide bonds were reduced with DTT, and newly exposed thiols were subsequently labeled with PEG-mal. (D) Representative western blot showing the migration pattern of the WT GFP-GluN2A subunit in HEK293T cells after sequential NEM-DTT-PEG-mal treatment. Uncropped western blot image is provided in the Supplementary Information (Fig. S1A). (E) Gel migration patterns of WT and mutated GFP-GluN2A subunits lacking extracellular disulfide bonds following NEM-DTT-PEG-mal treatment. The WT GFP-GluN2A subunit showed a major DTT-dependent PEG-mal mobility shift corresponding to reduced extracellular disulfide bonds, whereas the GFP-GluN2A-11C8S and GFP-GluN2A-11C11S subunits showed similar electrophoretic mobility. The asterisk indicates species with PEG-mal-labeled extracellular disulfide-bond-forming cysteine residues, and the arrowhead indicates species with PEG-mal-labeled non-extracellular cysteine residues. Uncropped western blot image is provided in the Supplementary Information (Fig. S1B). (F) Representative western blots showing the migration patterns of WT GFP-GluN2A and the indicated C+C subunits following NEM-DTT-PEG-mal treatment. The asterisk marks PEG-mal-labeled C+C subunits, the arrowhead marks the GFP-GluN2A-11C11S subunit lacking PEG-mal labeling, and the open arrowhead reflects incomplete PEG-mal labeling. Uncropped western blot image is provided in the Supplementary Information (Fig. S1C).

PEG-mal-labeled samples migrated more slowly than the untreated WT GFP-GluN2A subunit, indicating the presence of multiple free thiols (Fig. 1D, lane 1 vs. lane 2; Fig. S1A). Additional DTT treatment further slowed migration of the WT GFP-GluN2A subunit, indicating that reduction of preformed disulfide bonds exposed additional cysteine residues available for PEG-mal labeling (Fig. 1D, lane 2 vs. lane 3 and lane 4 vs. lane 5).

Comparison of the WT GFP-GluN2A subunit with the GFP-GluN2A-11C8S and GFP-GluN2A-11C11S subunits then allowed us to determine whether the DTT-dependent mobility shift originated from the predicted extracellular disulfide-bond-forming cysteine residues. Following NEM-DTT-PEG-mal treatment, the WT GFP-GluN2A subunit migrated more slowly than either the GFP-GluN2A-11C8S or GFP-GluN2A-11C11S subunits (Fig. 1E, asterisk in lane 4 vs. arrowhead in lanes 8 and 12; Fig. S1B), whereas the two mutated subunits showed similar electrophoretic mobility (Fig. 1E, lane 8 vs. lane 12). These results indicated that the major DTT-dependent PEG-mal mobility shift of the GFP-GluN2A subunit depended on the eight cysteine residues predicted to form extracellular disulfide bonds. The slower-migrating species observed for the GFP-GluN2A-11C8S and GFP-GluN2A-11C11S subunits after DTT treatment, compared with the corresponding samples without DTT, suggested the presence of intracellular disulfide bonds, because all extracellular cysteine residues were substituted and accessible free thiols had been pre-blocked with NEM (Fig. 1E, arrowhead in lanes 8 and 12 vs. lanes 7 and 11).

The ability of each predicted extracellular cysteine pair to form a disulfide bond was tested using four GFP-GluN2A constructs engineered to retain only one individual cysteine pair, with all other cysteine residues mutated to serine residues, hereafter referred to as C+C constructs (Fig. 1B). After NEM-DTT-PEG-mal treatment, all GFP-GluN2A C+C constructs exhibited a slower-migrating band compared with the GFP-GluN2A-11C11S subunit (Fig. 1F, asterisks vs. arrowhead; Fig. S1C), indicating that each of the four predicted extracellular cysteine pairs forms a disulfide bond within the GluN2A subunit.

Having confirmed these four disulfide bonds, we tested their contribution to NMDAR surface delivery. GFP-GluN2A constructs carrying serine substitutions of individual disulfide-bond-forming cysteine pairs (C87S-C320S, C429S-C455S, C436S-C456S, and C745S-C800S) were co-expressed with the GluN1-4a subunit in HEK293T cells, and relative surface expression was analyzed using an anti-GFP antibody (Fig. 2A). Disruption of each GluN2A disulfide bond reduced surface expression of GluN1-4a/GFP-GluN2A receptors compared with WT receptors, although the magnitude differed among individual mutant NMDARs. The strongest reduction was observed for receptors carrying the C436S-C456S mutation, whereas disruption of the C745-C800 bond had the mildest effect (Fig. 2B). These findings indicated that GluN2A disulfide bonds contributed to efficient surface expression of GluN1/GluN2A receptors.

**Figure 2.**
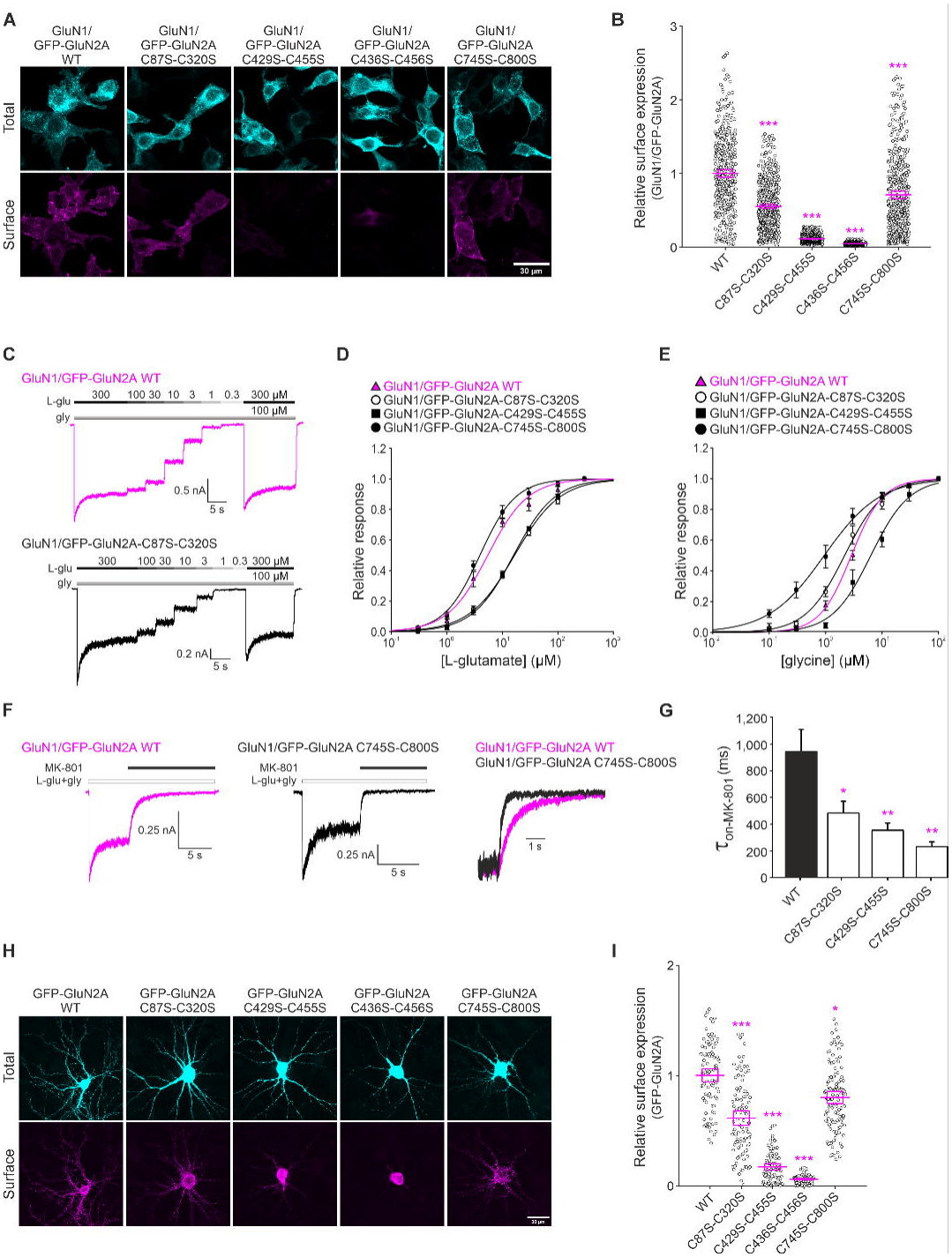
Disruption of GluN2A disulfide bonds affects surface expression and functional properties of GluN1/GluN2A receptors. (A) Representative images of HEK293T cells co-expressing WT or mutated GFP-GluN2A subunits together with the GluN1-4a subunit (indicated as GluN1 in the figure). Total and surface GFP-GluN2A signals (top and bottom rows, respectively) were labeled using an anti-GFP antibody 24 h after transfection. (B) Quantification of relative surface expression of NMDARs composed of WT or mutated GFP-GluN2A subunits co-expressed with the GluN1-4a subunit, measured by fluorescence microscopy. Kruskal–Wallis one-way ANOVA on ranks, *H* = 1672.470, df = 4, *p* < 0.001; Dunn’s post hoc test: \*\*\**p* < 0.001 for all mutant NMDARs vs. WT. Data points represent individual cells (*n* ≥ 392), and the magenta box plot represents mean ± SEM. Statistical analysis is provided in Supplementary information (Tables S1A–S1B). (C) Representative whole-cell voltage-clamp recordings from HEK293T cells expressing GluN1-4a/GFP-GluN2A WT or GluN1-4a/GFP-GluN2A-C87S-C320S receptors, showing L-glutamate concentration-response relationships. Currents were elicited by the indicated concentrations of L-glutamate (L-glu) in the continuous presence of 100 µM glycine (gly). (D, E) Normalized concentration-response curves for L-glutamate (D) and glycine (E) measured from HEK293T cells expressing NMDARs composed of WT or mutated GFP-GluN2A subunits together with the GluN1-4a subunit. The data were fitted using *Equation 1* (see Materials and Methods); for a summary of fitting parameters, see Tables 1 and 2. (F) Representative whole-cell voltage-clamp recordings from HEK293T cells expressing GluN1-4a/GFP-GluN2A or GluN1-4a/GFP-GluN2A-C745S-C800S receptors, showing the onset of MK-801 inhibition used to estimate channel open probability (P_o_). MK-801 (1 µM, black bar) was applied in the continuous presence of 1 mM L-glutamate (L-glu, white bar) and 100 µM glycine (gly, white bar). On the right, the onset of MK-801 inhibition for both receptors is overlaid and scaled to the response of GluN1-4a/GFP-GluN2A receptors. (G) Summary of the τ_on-MK-801_ values for NMDARs composed of WT or mutated GFP-GluN2A subunits co-expressed with the GluN1-4a subunit obtained by fitting the data using *Equation 2* (see Materials and Methods and Table 3). One-way ANOVA, *F*(3, 16) = 8.072*, p* = 0.002; post hoc Tukey’s test: \**p* < 0.050, \*\**p* < 0.010 for WT vs. mutant NMDARs. (H) Representative images of cultured hippocampal neurons (DIV21) expressing WT or mutated GFP-GluN2A subunits. Total and surface GFP-GluN2A signals (top and bottom rows, respectively) were detected using an anti-GFP antibody 24 h after transfection. (I) Quantification of relative surface expression of NMDARs containing WT or mutated GFP-GluN2A subunits, measured by fluorescence microscopy in cultured hippocampal neurons. Kruskal–Wallis one-way ANOVA on ranks, *H* = 344.987, df = 4, *p* < 0.001; Dunn’s post hoc test: \**p* < 0.050 and \*\*\**p* < 0.001 for all mutant NMDARs vs. WT. Data points represent individual cells (*n* ≥ 86), and the magenta box plot represents mean ± SEM. Statistical analysis is provided in Supplementary information (Tables S2A–S2B).

**Table 1.** Summary of the L-glutamate concentration-response relationship analysis at WT and mutant GluN1/GluN2A and GluN1/GluN2B receptors expressed in HEK293T cells with or without GFP tag.

| Receptor | EC<sub>50</sub> L-glutamate (μM) | *h* | *n* | Receptor | EC<sub>50</sub> L-glutamate (μM) | *h* | *n* |
|---|---|---|---|---|---|---|---|
| GluN1-4a/GFP-GluN2A | 5.78 ± 1.12 | 1.22 ± 0.07 | 4 | GluN1-4a/GluN2A<sup>a</sup> | 5.27 ± 0.62 | 1.20 ± 0.05 | 8 |
| GluN1-4a/GFP-GluN2A C87S-C320S | 16.72 ± 1.12*** | 1.06 ± 0.03 | 6 | GluN1-4a/GluN2A C87S-C320S | 18.02 ± 3.15*** | 1.37 ± 0.07 | 4 |
| GluN1-4a/GFP-GluN2A C429S-C455S | 14.82 ± 1.33*** | 1.16 ± 0.06 | 5 | GluN1-4a/GluN2A C429S-C455S | 12.34 ± 1.50** | 1.34 ± 0.08 | 5 |
| GluN1-4a/GFP-GluN2A C436S-C456S | NR | - | 10 | GluN1-4a/GluN2A C436S-C456S | NR | - | 6 |
| GluN1-4a/GFP-GluN2A C745S-C800S | 4.42 ± 0.73 | 1.42 ± 0.08 | 5 | GluN1-4a/GluN2A C745S-C800S | 5.53 ± 0.59 | 1.31 ± 0.09 | 7 |
| GluN1-4a/GFP-GluN2B | 2.42 ± 0.36 | 1.31 ± 0.07 | 6 | GluN1-4a/GluN2B | 1.92 ± 0.19 | 1.30 ± 0.05 | 9 |
| GluN1-4a/GFP-GluN2B C86S-C321S | 1.74 ± 0.05 | 1.13 ± 0.05 | 5 | GluN1-4a/GluN2B C86S-C321S | 1.86 ± 0.29 | 1.01 ± 0.04 | 6 |
| GluN1-4a/GFP-GluN2B C429S-C456S | NR | - | 11 | GluN1-4a/GluN2B C429S-C456S | NR | - | 5 |
| GluN1-4a/GFP-GluN2B C436S-C457S | NR | - | 9 | GluN1-4a/GluN2B C436S-C457S | NR | - | 5 |
| GluN1-4a/GFP-GluN2B C746S-C801S | 4.52 ± 0.68* | 1.42 ± 0.13 | 5 | GluN1-4a/GluN2B C746S-C801S | 4.00 ± 0.50*** | 1.36 ± 0.08 | 6 |

Data are presented as mean ± SEM. EC<sub>50</sub> values (in μM) and Hill coefficients (*h*) were obtained by fitting the data using *Equation 1*; *n* corresponds to the number of cells analyzed; NR indicates “not responding”. Differences between tagged and untagged NMDARs were considered statistically insignificant by Student’s *t* test. One-way ANOVA: WT and mutant GluN1/GFP-GluN2A receptors, *F*(3,16) = 32.131, *p* < 0.001; WT and mutant GluN1/GFP-GluN2B receptors, *F*(2,13) = 10.456, *p* = 0.002; WT and mutant GluN1/GluN2A receptors, *F*(3,20) = 19.204; *p* < 0.001; WT and mutant GluN1/GluN2B receptors, *F*(2,18) = 13.537; *p* < 0.001. Post hoc Tukey’s test: \**p* < 0.050, \*\**p* < 0.010, and \*\*\**p* < 0.001 for mutant vs. the corresponding WT NMDARs.
Statistical analysis is provided in Supplementary information (Tables S16A–S16D).
<sup>a</sup> GluN1-4a/GluN2A WT values were previously reported in [19] and are reused here as the shared control dataset.

**Table 2.** Summary of the glycine concentration-response relationship analysis at WT and mutant GluN1/GluN2A and GluN1/GluN2B receptors expressed in HEK293T cells with or without GFP tag.

| Receptor | EC<sub>50</sub> glycine (μM) | *h* | *n* | Receptor | EC<sub>50</sub> glycine (μM) | *h* | *n* |
|---|---|---|---|---|---|---|---|
| GluN1-4a/GFP-GluN2A | 2.91 ± 0.38 | 1.58 ± 0.09 | 4 | GluN1-4a/GluN2A<sup>a</sup> | 2.09 ± 0.11 | 1.37 ± 0.03 | 4 |
| GluN1-4a/GFP-GluN2A C87S-C320S | 2.31 ± 0.31 | 1.33 ± 0.08 | 6 | GluN1-4a/GluN2A C87S-C320S | 4.49 ± 1.10 | 1.47 ± 0.08 | 4 |
| GluN1-4a/GFP-GluN2A C429S-C455S | 6.87 ± 0.86*** | 1.36 ± 0.10 | 5 | GluN1-4a/GluN2A C429S-C455S | 6.82 ± 1.17*** | 1.51± 0.15 | 4 |
| GluN1-4a/GFP-GluN2A C436S-C456S | NT | - | - | GluN1-4a/GluN2A C436S-C456S | NT | - | - |
| GluN1-4a/GFP-GluN2A C745S-C800S | 1.21 ± 0.36 | 0.95 ± 0.06 | 5 | GluN1-4a/GluN2A C745S-C800S | 1.09 ± 0.18 | 1.03 ± 0.04 | 5 |
| GluN1-4a/GFP-GluN2B | 0.35 ± 0.08 | 0.86 ± 0.05 | 4 | GluN1-4a/GluN2B<sup>a</sup> | 0.41 ± 0.08 | 0.96 ± 0.05 | 5 |
| GluN1-4a/GFP-GluN2B C86S-C321S | 1.54 ± 0.36* | 1.22 ± 0.14 | 5 | GluN1-4a/GluN2B C86S-C321S | 1.02 ± 0.10*** | 0.97 ± 0.08 | 5 |
| GluN1-4a/GFP-GluN2B C429S-C456S | NT | - | - | GluN1-4a/GluN2B C429S-C456S | NT | - | - |
| GluN1-4a/GFP-GluN2B C436S-C457S | NT | - | - | GluN1-4a/GluN2B C436S-C457S | NT | - | - |
| GluN1-4a/GFP-GluN2B C746S-C801S | 0.76 ± 0.13 | 0.97 ± 0.02 | 5 | GluN1-4a/GluN2B C746S-C801S | 0.48 ± 0.05 | 0.93 ± 0.04 | 6 |

Data are presented as mean ± SEM. EC<sub>50</sub> values (in μM) and Hill coefficients (*h*) were obtained by fitting the data using *Equation 1*; *n* corresponds to the number of cells analyzed; NT indicates “not tested”. Differences between tagged and untagged NMDARs were assessed using Student’s *t* test. One-way ANOVA: WT and mutant GluN1/GFP-GluN2A receptors, *F*(3,16) = 22.277; *p* < 0.001; WT and mutant GluN1/GFP-GluN2B receptors, *F*(2,11) = 6.127; *p* < 0.05; WT and mutant GluN1/GluN2A receptors, *F*(3,13) = 10.554; *p* < 0.001; WT and mutant GluN1/GluN2B receptors, *F*(2,13) = 18.344; *p* < 0.001. Post hoc Tukey’s test: \**p* < 0.050, \*\**p* < 0.010, and \*\*\**p* < 0.001 for mutant vs. the corresponding WT NMDARs.
Statistical analysis is provided in Supplementary information (Tables S17A–S17D).
<sup>a</sup> GluN1-4a/GluN2A WT and GluN1-4a/GluN2B WT values were previously reported in [19] and are reused here as the shared control dataset.

Functional analysis was then performed using whole-cell patch-clamp recordings. HEK293T cells expressing GluN1-4a/GFP-GluN2A-C436S-C456S receptors showed no detectable current responses to 1 mM L-glutamate (n > 10), most likely because of their strongly reduced surface expression (Fig. 2B). For the remaining three mutant receptors, concentration-response curves were generated for L-glutamate (Fig. 2C) and glycine, and EC_50_ values were calculated (Fig. 2D–E). Disruption of the C87-C320 and C429-C455 bonds increased the EC_50_ value for L-glutamate, whereas disruption of the C745-C800 bond did not affect L-glutamate sensitivity. For glycine, the EC_50_ value was increased by disruption of the C429-C455 bond, whereas disruption of the C87-C320 and C745-C800 bonds did not alter glycine sensitivity (Tables 1 and 2). Linear regression analysis revealed no statistically significant correlation between relative surface expression and EC_50_ values for either L-glutamate or glycine (Fig. S2A–B). Inhibition kinetics with 1 µM MK-801 further showed reduced τ_on-MK-801_ values for all functional GluN1-4a/GluN2A receptors carrying disulfide-bond mutations compared with WT receptors (Fig. 2F), with the strongest reduction observed for GluN1-4a/GFP-GluN2A-C745S-C800S receptors (Fig. 2G; Table 3). Based on these values, open probability (P_o_) was calculated and plotted against relative surface expression. Linear regression analysis showed no statistically significant correlation between surface expression and P_o_ values (Fig. S2C). Similar trends in EC_50_ values for L-glutamate and glycine, as well as τ_on-MK-801_ values, were observed for tagged and untagged WT and mutant GluN1/GluN2A receptors (Tables 1–3). These data showed that disruption of individual GluN2A disulfide bonds reduced receptor surface expression and altered their function in some cases, but the functional changes did not simply correlate with the degree of surface expression.

The surface-delivery defect observed in HEK293T cells was also evident in neurons. Cultured hippocampal neurons were transfected with WT or mutated GFP-GluN2A subunits, and surface expression was analyzed using an anti-GFP antibody (Fig. 2H). Consistent with the HEK293T cell data, disruption of individual GluN2A disulfide bonds reduced the surface expression of GluN2A-containing NMDARs in hippocampal neurons, with the strongest reduction observed for the C436S-C456S subunit (Fig. 2I). Thus, GluN2A disulfide bonds supported efficient NMDAR surface delivery in both heterologous cells and neurons.

### The GluN2B subunit contains four extracellular disulfide bonds required for efficient NMDAR surface delivery

A parallel biochemical analysis was performed for the GluN2B subunit. Similar to the GluN2A subunit, the GluN2B subunit contains 11 extracellular cysteine residues, eight of which are predicted to form four disulfide bonds (Fig. 3A). To assess whether the predicted extracellular cysteine pairs form disulfide bonds, we generated two GFP-GluN2B constructs: GFP-GluN2B-11C8S, in which the eight cysteine residues predicted to form extracellular disulfide bonds were substituted with serine residues, and GFP-GluN2B-11C11S, in which all 11 extracellular cysteine residues were replaced with serine residues (Fig. 3B). HEK293T cells co-expressing GluN1-4a and WT or mutated GFP-GluN2B subunits were subjected to the NEM-DTT-PEG-mal assay as described above. SDS-PAGE followed by western blot analysis revealed that the WT GFP-GluN2B subunit contains both free cysteine residues and disulfide-bond-forming cysteine residues. PEG-mal-labeled samples migrated more slowly than the untreated WT GFP-GluN2B subunit, indicating the presence of free thiols, whereas additional DTT treatment further slowed migration, consistent with the presence of disulfide bonds in the GluN2B subunit (Fig. 3C; Fig. S1D). The slower-migrating band likely resulted from reduction of preformed disulfide bonds followed by PEG-mal labeling, whereas the fastest-migrating band likely reflected incomplete PEG-mal labeling (Fig. 3C, asterisk vs. open arrowhead).

**Figure 3.**
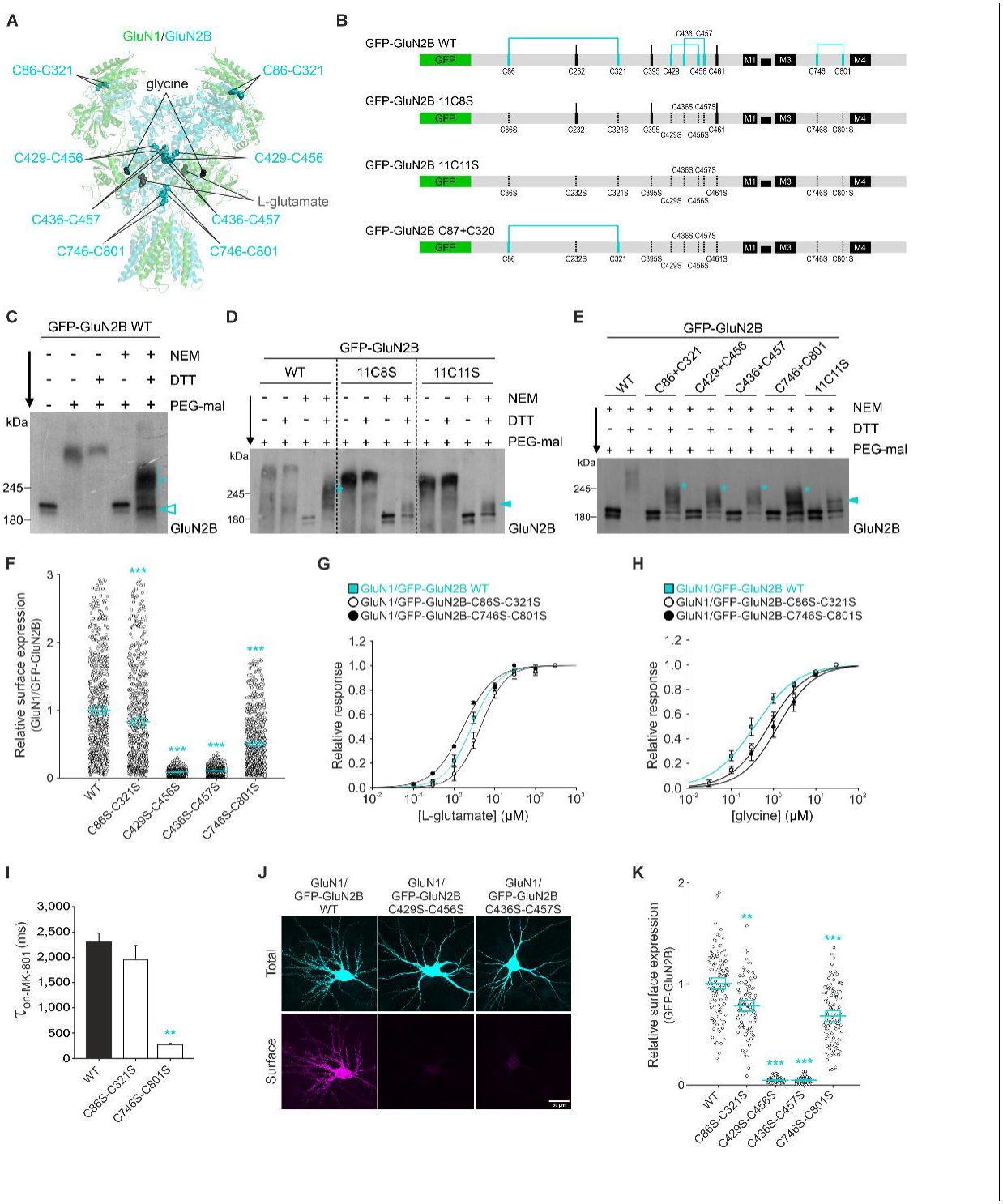
Four disulfide bonds are formed within the GluN2B subunit and their disruption affects surface expression and functional properties of GluN1/GluN2B receptors. (A) The structural model of the NMDAR, composed of GluN1 (green) and GluN2B (cyan) subunits (PDB: 5IOU), shown with L-glutamate and glycine molecules bound within the ligand-binding domains. Cysteine residues predicted to form disulfide bonds within the GluN2B subunit are labeled in cyan. (B) Schematic representation of the WT GFP-GluN2B subunit and cysteine-to-serine GFP-GluN2B constructs designed to disrupt individual disulfide bonds. The positions of extracellular cysteine residues are indicated, with each predicted disulfide bond shown by a solid color-matched line and substituted cysteine residues marked by dashed lines. (C) Representative western blot showing the migration pattern of the WT GFP-GluN2B subunit in HEK293T cells after sequential NEM–DTT–PEG-mal treatment. The asterisk marks the electrophoretic mobility shift resulting from disulfide-bond reduction followed by PEG-mal labeling, whereas the open arrowhead reflects incomplete PEG-mal labeling. Uncropped western blot image is provided in the Supplementary Information (Fig. S1D). (D) Gel migration patterns of WT and mutated GFP-GluN2B subunits lacking extracellular disulfide bonds following NEM-DTT-PEG-mal treatment. The WT GFP-GluN2B subunit showed a major DTT-dependent PEG-mal mobility shift corresponding to reduced extracellular disulfide bonds, whereas the GFP-GluN2B-11C8S and GFP-GluN2B-11C11S subunits showed similar electrophoretic mobility. The asterisk indicates species with PEG-mal-labeled extracellular disulfide-bond-forming cysteine residues, and the arrowhead indicates species with PEG-mal-labeled non-extracellular cysteine residues. Uncropped western blot image is provided in the Supplementary Information (Fig. S1E). (E) Representative western blots showing the migration patterns of WT GFP-GluN2B and the indicated C+C subunits following NEM-DTT-PEG-mal treatment. The asterisk marks PEG-mal-labeled C+C subunits and the arrowhead marks the GFP-GluN2B-11C11S subunit lacking PEG-mal labeling. Uncropped western blot image is provided in the Supplementary Information (Fig. S1F). (F) Quantification of relative surface expression of NMDARs composed of WT or mutated GFP-GluN2B subunits co-expressed with the GluN1-4a subunit (indicated as GluN1 in the figure), measured by fluorescence microscopy. Kruskal–Wallis one-way ANOVA on ranks, *H* = 1359.490, df = 4, *p* < 0.001; Dunn’s post hoc test: \*\*\**p <* 0.001 for all mutant NMDARs vs. WT. Data points represent individual cells (*n* ≥ 419), and the cyan box plot represents mean ± SEM. Statistical analysis is provided in Supplementary information (Tables S3A–S3B). (G, H) Normalized concentration-response curves for L-glutamate (G) and glycine (H) measured from HEK293T cells expressing NMDARs composed of WT or mutated GFP-GluN2B subunits together with the GluN1-4a subunit. The data were fitted using *Equation 1* (see Materials and Methods); for a summary of fitting parameters, see Tables 1 and 2. (I) Summary of the τ_on-MK-801_ values for NMDARs composed of WT or mutated GFP-GluN2B subunits co-expressed with the GluN1-4a subunit obtained by fitting the data using *Equation 2* (see Materials and Methods and Table 3). Kruskal–Wallis one-way ANOVA on ranks, *H* = 9.926, df = 2, *p* < 0.001; Dunn’s post hoc test: \*\**p* < 0.010 for WT vs. mutant NMDARs. (J) Representative images of cultured hippocampal neurons (DIV21) expressing WT or mutated GFP-GluN2B subunits. Total and surface GFP-GluN2B signals (top and bottom rows, respectively) were detected using an anti-GFP antibody 24 h after transfection. (K) Quantification of relative surface expression of NMDARs containing WT or mutated GFP-GluN2B subunits, measured by fluorescence microscopy in cultured hippocampal neurons. Kruskal–Wallis one-way ANOVA on ranks, *H* = 360.882, df = 4, *p* < 0.001; Dunn’s post hoc test: \*\**p* < 0.010 and \*\*\**p* < 0.001 for all mutant NMDARs vs WT. Data points represent individual cells (*n* ≥ 86), and the cyan box plot represents mean ± SEM. Statistical analysis is provided in Supplementary information (Tables S4A–S4B).

The DTT-dependent mobility shift was then mapped to the predicted extracellular disulfide-bond-forming cysteine residues by comparing the WT GFP-GluN2B subunit with the GFP-GluN2B-11C8S and GFP-GluN2B-11C11S subunits. Following NEM-DTT-PEG-mal treatment, the GFP-GluN2B-11C8S and GFP-GluN2B-11C11S subunits showed similar electrophoretic mobility (Fig. 3D, arrowhead in lane 8 vs. lane 12; Fig. S1E), whereas the WT GFP-GluN2B subunit migrated more slowly (Fig. 3D, asterisk in lane 4). These results indicated that the major DTT-dependent PEG-mal mobility shift of the GFP-GluN2B subunit depended on the eight cysteine residues predicted to form extracellular disulfide bonds, with no evidence for additional extracellular disulfide bonds beyond the four predicted cysteine pairs.

Next, four GFP-GluN2B C+C constructs were used to test each predicted extracellular cysteine pair individually. After NEM-DTT-PEG-mal treatment, all GFP-GluN2B C+C constructs showed slower migration than the GFP-GluN2B-11C11S subunit (Fig. 3E, asterisks vs. arrowhead; Fig. S1F), demonstrating that each of the four predicted extracellular cysteine pairs forms a disulfide bond within the GluN2B subunit.

The contribution of GluN2B disulfide bonds to surface delivery was examined using WT or mutant GluN1-4a/GFP-GluN2B receptors expressed in HEK293T cells. Disruption of individual GluN2B disulfide bonds reduced receptor surface expression, with the strongest reductions observed for mutations disrupting the two LBD-localized disulfide bonds, C429-C456 and C436-C457 (Fig. 3F). This pattern was broadly similar to that observed for GluN2A-containing receptors.

Functional recordings showed that HEK293T cells expressing GluN1-4a/GFP-GluN2B-C429S-C456S or GluN1-4a/GFP-GluN2B-C436S-C457S receptors, as well as their untagged counterparts, did not produce detectable current responses, consistent with their low surface expression (Fig. 3F). Among the remaining receptor combinations, GluN1-4a/GFP-GluN2B-C746S-C801S receptors showed a higher EC_50_ value for L-glutamate compared with WT receptors, whereas GluN1-4a/GFP-GluN2B-C86S-C321S receptors did not alter L-glutamate sensitivity (Fig. 3G; Table 1). In contrast, glycine sensitivity was reduced by disruption of the C86-C321 bond, as reflected by an increased EC_50_ value, whereas disruption of the C746-C801 bond did not affect the glycine EC_50_ value (Fig. 3H; Table 2). MK-801 inhibition kinetics revealed decreased τ_on-MK-801_ values for GluN1-4a/GFP-GluN2B-C746S-C801S receptors compared with WT receptors, whereas GluN1-4a/GFP-GluN2B-C86S-C321S receptors did not show a change (Fig. 3I; Table 3). Similar trends in EC_50_ values for L-glutamate and glycine, as well as τ_on-MK-801_ values, were observed for tagged and untagged WT and mutant GluN1/GluN2B receptors (Table 1–3). Thus, disruption of individual GluN2B disulfide bonds reduced surface expression, whereas the associated functional changes did not simply reflect the degree of surface delivery.

**Table 3.** Summary of time constants and P_o_ values from MK-801 inhibition kinetics in WT and mutant NMDARs expressed in HEK293T cells, with or without fluorescent tags.

| **Receptor** | τ<sub>on-MK-801</sub> | **P<sub>o</sub>** | ***n (τ<sub>on-MK-801</sub>/P<sub>o</sub>) | **Receptor** | τ<sub>on-MK-801</sub> | ***n*** |
|---|---|---|---|---|---|---|
| GluN1-4a/<br>GFP-GluN2A | 942.79 ± 166.37 | 0.053 ± 0.009 | 5/5 | GluN1-4a/<br>GluN2A | 901.97 ± 27.44 | 5 |
| GluN1-4a/<br>GFP-GluN2A C87S-C320S | 483.42 ± 88.25* | 0.119 ± 0.015 | 5/5 | GluN1-4a/<br>GluN2A C87S-C320S | 456.99 ± 65.43*** | 4 |
| GluN1-4a/<br>GFP-GluN2A C429S-C455S | 354.68 ± 53.48** | 0.178 ± 0.021*** | 6/6 | GluN1-4a/<br>GluN2A C429S-C455S | 397.92 ± 46.34*** | 5 |
| GluN1-4a/<br>GFP-GluN2A C745S-C800S | 231.61 ± 36.14** | 0.258 ± 0.018*** | 4/4 | GluN1-4a/<br>GluN2A C745S-C800S | 194.28 ± 16.11*** | 4 |
| GluN1-4a/<br>GFP-GluN2B | 2,305.93 ±129.12 | 0.020 ± 0.007 | 4/4 | GluN1-4a/<br>GluN2B | 1,874.14 ± 176.32 | 5 |
| GluN1-4a/<br>GFP-GluN2B-C86S-C321S | 1,957.42 ± 275.72 | 0.007 ± 0.000 | 5/5 | GluN1-4a/<br>GluN2B C86S-C321S | 2,374.27 ± 220.84 | 3 |
| GluN1-4a/<br>GFP-GluN2B-C746S-C801S | 272.98 ± 19.93** | 0.143 ± 0.027 | 5/4 | GluN1-4a/<br>GluN2B C746S-C801S | 331.87 ± 38.57*** | 3 |

Data are presented as mean ± SEM; τ<sub>on-MK-801</sub> values (in ms) were obtained by fitting the data using *Equation 2*, and P<sub>o</sub> values were estimated based on fitting the inhibition onset of MK-801 to a kinetic model using Gepasi (see Materials and Methods); *n* corresponds to the number of cells analyzed (for GFP-tagged receptors, n values are reported as τon-MK-801/P□.). Differences between tagged and untagged NMDARs were assessed using Student’s *t* tests or Mann–Whitney rank-sum tests, as appropriate based on data normality. For τ<sub>on-MK-801</sub>, WT and mutant GluN1-4a/GFP-GluN2A receptors were analyzed using one-way ANOVA, *F*(3,16) = 8.072; *p* = 0.002; WT and mutant GluN1/GFP-GluN2B receptors were analyzed using Kruskal–Wallis one-way ANOVA on ranks, *H* = 9.926, df = 2, *p* < 0.001; WT and mutant GluN1-4a/GluN2A receptors were analyzed using one-way ANOVA, *F*(3,14) = 51.463; *p* < 0.001; WT and mutant GluN1-4a/GluN2B receptors were analyzed using one-way ANOVA, *F*(2,8) = 27.260; *p* < 0.001. For P<sub>o</sub>, WT and mutant GluN1-4a/GFP-GluN2A receptors were analyzed using one-way ANOVA, *F*(3,16) = 24.061; *p* < 0.001; WT and mutant GluN1/GFP-GluN2B receptors were analyzed using Kruskal–Wallis one-way ANOVA on ranks, *H* = 9.093, df = 2, *p* = 0.001. Post hoc Tukey’s or Dunn’s tests, as appropriate: \**p* < 0.05, \*\**p* < 0.010, and \*\*\**p* < 0.001 for mutant vs. the corresponding WT NMDARs.
Statistical analysis is provided in Supplementary information (Tables S18A–S18G).

Neuronal surface labeling supported the same conclusion. Cultured hippocampal neurons transfected with WT or mutated GFP-GluN2B subunits showed reduced surface expression of GluN2B-containing NMDARs after disruption of individual disulfide bonds, with the strongest reductions observed for the C429S-C456S and C436S-C457S constructs (Fig. 3J–K). These results indicated that GluN2B disulfide bonds supported efficient NMDAR surface delivery in neurons.

### Synchronized ER release reveals impaired early trafficking of GluN2A- and GluN2B-containing receptors with disrupted disulfide bonds

To test whether early trafficking is compromised by disulfide bond disruptions in GluN2A and GluN2B subunits, we used the ARIAD system, which enables synchronized release of membrane proteins from the ER upon addition of the ARIAD ligand (AL) [39, 40]. We therefore used our previously described ARIAD-GluN1-1a construct to synchronize ER release of GluN1/GluN2 receptors [19, 29]. HEK293T cells were co-transfected with ARIAD-GluN1-1a and either WT or mutated GluN2A or GluN2B subunits. AL was applied for 60 min, a time point selected based on our recent data [29], followed by surface NMDAR labeling using an anti-mNeonGreen antibody (Fig. 4A). Disruption of individual GluN2A or GluN2B disulfide bonds reduced receptor surface delivery after AL-induced ER release. The relative surface expression patterns corresponded to those observed for overexpressed GluN1-4a/GFP-GluN2A and GluN1-4a/GFP-GluN2B receptors (Fig. 2B and 3F), with the strongest reductions caused by mutations disrupting the corresponding disulfide bonds: C429-C455 and C436-C456 in the GluN2A subunit, and C429-C456 and C436-C457 in the GluN2B subunit (Fig. 4B–C). These data indicated that GluN2A and GluN2B disulfide bonds contributed to efficient early NMDAR trafficking.

**Figure 4.**
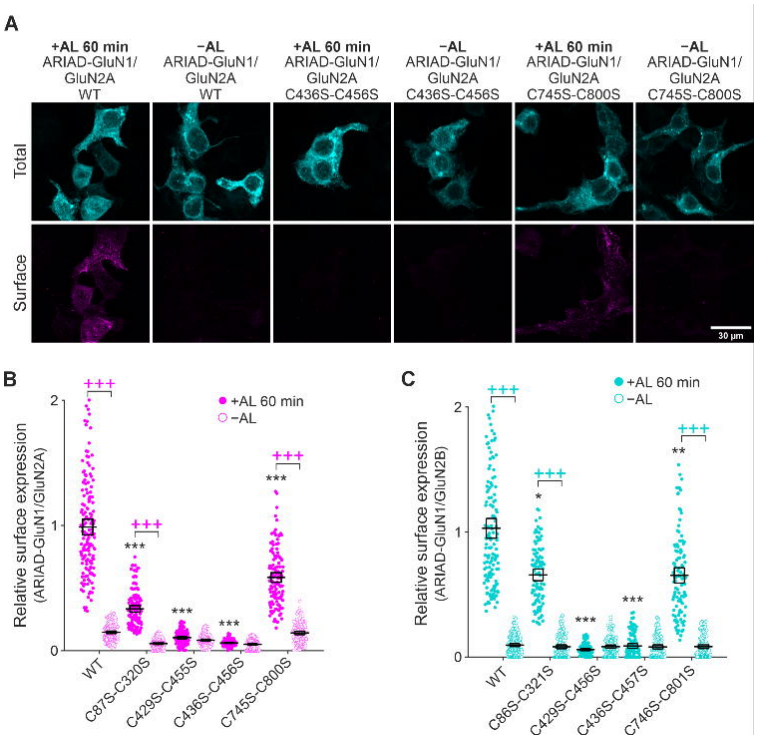
Synchronized ER release reveals impaired early trafficking of GluN2A-and GluN2B-containing receptors with disrupted disulfide bonds. (A) Representative microscopy images of HEK293T cells co-expressing WT or mutated GluN2A subunits together with the ARIAD-mNeonGreen-GluN1-1a (indicated as ARIAD-GluN1 in the figure) subunit in the presence (60 min) or absence of ARIAD ligand (AL). The total and surface signals of NMDARs (top and bottom rows, respectively) were detected using an anti-mNeonGreen antibody 24 h after transfection. (B, C) Quantification of relative surface expression of NMDARs composed of the ARIAD-GluN1-1a subunit co-expressed with WT or mutated GluN2A subunits (B) or with WT or mutated GluN2B subunits (C), measured by fluorescence microscopy. Filled markers represent cells incubated with AL for 60 min. For ARIAD-GluN1-1a/GluN2A, two-way ANOVA revealed significant effects of mutation, *F*(4, 1217) = 358.01, *p* < 0.001, and AL treatment, *F*(1, 1217) = 952.64, *p* < 0.001. Statistical analysis is provided in Supplementary information (Tables S5A–S5C). For ARIAD-GluN1-1a/GluN2B receptors, two-way ANOVA revealed significant effects of mutation, *F*(4, 992) = 114.14, *p <* 0.001, and AL treatment, *F*(1, 992) = 491.62, *p <* 0.001. Post hoc Tukey’s test: \**p* < 0.050, *\*\*p* < 0.010 and *\*\*\*p* < 0.001 for comparisons between WT and mutant ARIAD-GluN1-1a/GluN2A or ARIAD-GluN1-1a/GluN2B receptors in the presence of AL; *+++p* < 0.001 for comparisons between the absence and presence of AL. Statistical analysis is provided in Supplementary information (Tables S6A–S6C). Data points represent individual cells (*n* ≥ 94), and the black box represents the mean ± SEM.

### Disease-associated GluN2 cysteine variants impair NMDAR surface delivery

Based on information from the GRIN Variant Database available through the RareVariants portal (https://www.rarevariants.org/), we selected three disease-associated variants replacing cysteine residues forming GluN2 disulfide bonds: GluN2A-C436R, GluN2B-C436R, and GluN2B-C456Y (Fig. 5A–B) [22, 24, 25]. Microscopy analysis revealed a strong reduction in the relative surface expression of hGluN1-4a/hGluN2 receptors carrying each of these variants in both HEK293T cells (Fig. 5C–D) and cultured hippocampal neurons (Fig. 5E–H). Consistent with this trafficking defect, whole-cell patch-clamp recordings showed no detectable current responses to 1 mM L-glutamate in HEK293T cells expressing any of the three mutant hGluN1-4a/hGluN2 receptors (n > 10). These data indicated that disease-associated substitutions of cysteine residues involved in GluN2 disulfide bond formation severely impaired NMDAR surface delivery, consistent with the effects observed for the corresponding double-serine substitutions.

**Figure 5.**
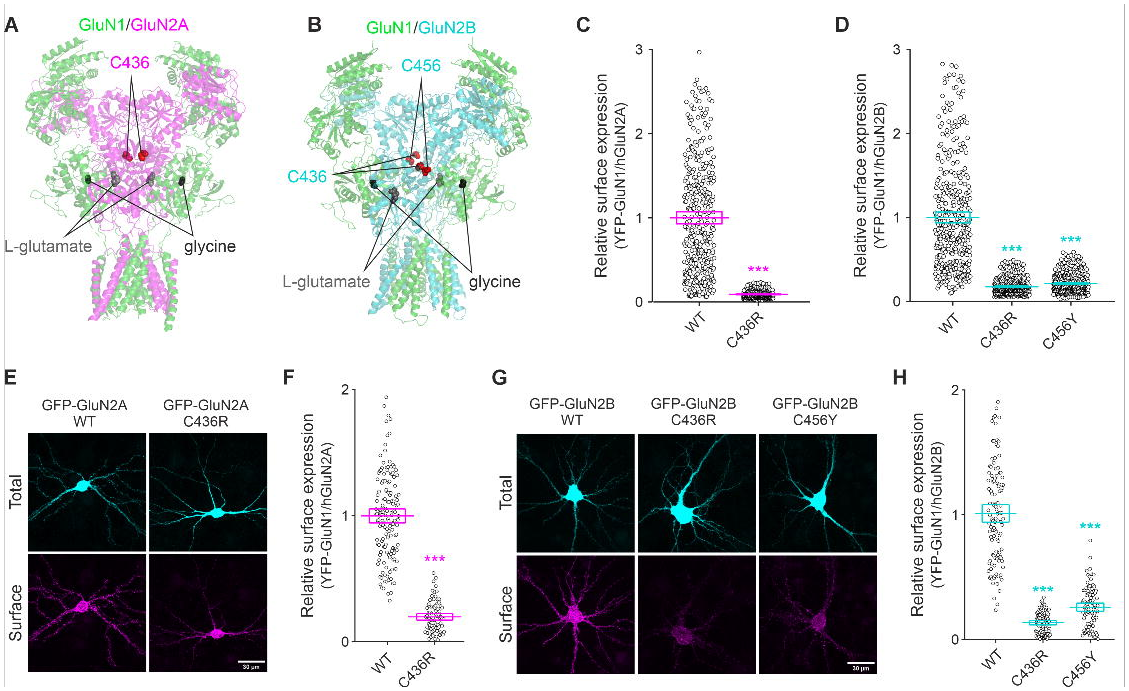
Disease-associated GluN2A and GluN2B cysteine variants affect surface expression of NMDARs similarly to the corresponding disulfide-bond-disrupting mutations. (A) Structural model of the NMDAR composed of GluN1 subunits (green) and GluN2A subunits (magenta) based on PDB: 7EU7, with L-glutamate and glycine bound within the ligand-binding domains. The disease-associated cysteine residue C436 in the GluN2A subunit is highlighted in red. (B) Structural model of the NMDAR composed of GluN1 subunits (green) and GluN2B subunits (cyan) based on PDB: 5IOU, with L-glutamate and glycine bound within the ligand-binding domains. The disease-associated cysteine residues C436 and C456 in the GluN2B subunit are highlighted in red. (C, D) Quantification of relative surface expression of NMDARs composed of the YFP-GluN1-1a subunit (indicated as YFP-GluN1 in the figure) co-expressed with either WT or the disease-associated GluN2A-C436R variant (C), or WT or disease-associated GluN2B-C436R and GluN2B-C456Y variants (D), measured by fluorescence microscopy. For GluN2A, statistical comparison was performed using the Mann–Whitney rank sum test with Yates continuity correction, *U* = 4310.000, *p* < 0.001; \*\*\**p <* 0.001 for WT vs. mutant NMDARs. Data points represent individual cells (*n* ≥ 372), and the magenta box plot represents mean ± SEM. For GluN2B, Kruskal–Wallis one-way ANOVA on ranks, *H* = 642.582, df = 2, *p* < 0.001; Dunn’s post hoc test; \*\*\**p <* 0.001 for WT vs. mutant NMDARs. Data points represent individual cells (*n* ≥ 378), and the cyan box plot represents mean ± SEM. Statistical analysis is provided in Supplementary information (Tables S7 and S8A–B). (E, G) Representative images of cultured hippocampal neurons (DIV21) expressing WT or mutated GFP-GluN2A subunits (E) or WT or mutated GFP-GluN2B subunit (G). Total and surface GFP-GluN2A or GFP-GluN2B signals (top and bottom rows, respectively) were detected using an anti-GFP antibody 24 h after transfection. (F, H) Quantification of relative surface expression of NMDARs composed of the YFP-GluN1-1a subunit co-expressed with either WT or the disease-associated GluN2A-C436R variant (F), or WT or disease-associated GluN2B-C436R and GluN2B-C456Y variants (H), measured by fluorescence microscopy in cultured hippocampal neurons. For GluN2A, statistical comparison was performed using the Mann–Whitney rank sum test with Yates continuity correction, *U* = 59.000, *p* < 0.001; \*\*\**p <* 0.001 for WT vs. mutant NMDARs. Data points represent individual cells (*n* ≥ 82), and the magenta box plot represents mean ± SEM. For GluN2B, Kruskal–Wallis one-way ANOVA on ranks, *H* = 217.941, df = 2, *p* < 0.001; Dunn’s post hoc test: \*\*\**p <* 0.001 for WT vs. mutant NMDARs. Data points represent individual cells (*n* ≥ 94), and the cyan box plot represents mean ± SEM. Statistical analysis is provided in Supplementary information (Tables S9 and S10A–B).

### The GluN3A subunit contains five extracellular disulfide bonds, including two newly identified

The extracellular region of the GluN3A subunit contains 12 cysteine residues, including six cysteine residues previously predicted to form three disulfide bonds (Fig. 6A) [27]. Two GFP-GluN3A constructs were generated: GFP-GluN3A-12C6S, in which all six previously predicted disulfide-bond-forming cysteine residues were substituted with serine residues, and GFP-GluN3A-12C12S, in which all 12 extracellular cysteine residues were replaced with serine residues (Fig. 6B). HEK293T cells co-expressing GluN1-4a and WT or mutated GFP-GluN3A subunits were subjected to the NEM-DTT-PEG-mal assay as described above. SDS-PAGE followed by western blot analysis revealed that the WT GFP-GluN3A subunit contains both free cysteine residues and disulfide-bond-forming cysteine residues. PEG-mal-labeled samples migrated more slowly than the untreated WT GFP-GluN3A subunit, indicating the presence of multiple free thiols, whereas additional DTT treatment further slowed migration of the WT GFP-GluN3A subunit, consistent with the presence of disulfide bonds (Fig. 6C; Fig. S1G). The slower-migrating band likely resulted from reduction of preformed disulfide bonds followed by PEG-mal labeling, whereas the fastest-migrating band likely reflected incomplete PEG-mal labeling (Fig. 6C, asterisk vs. open arrowhead).

**Figure 6.**
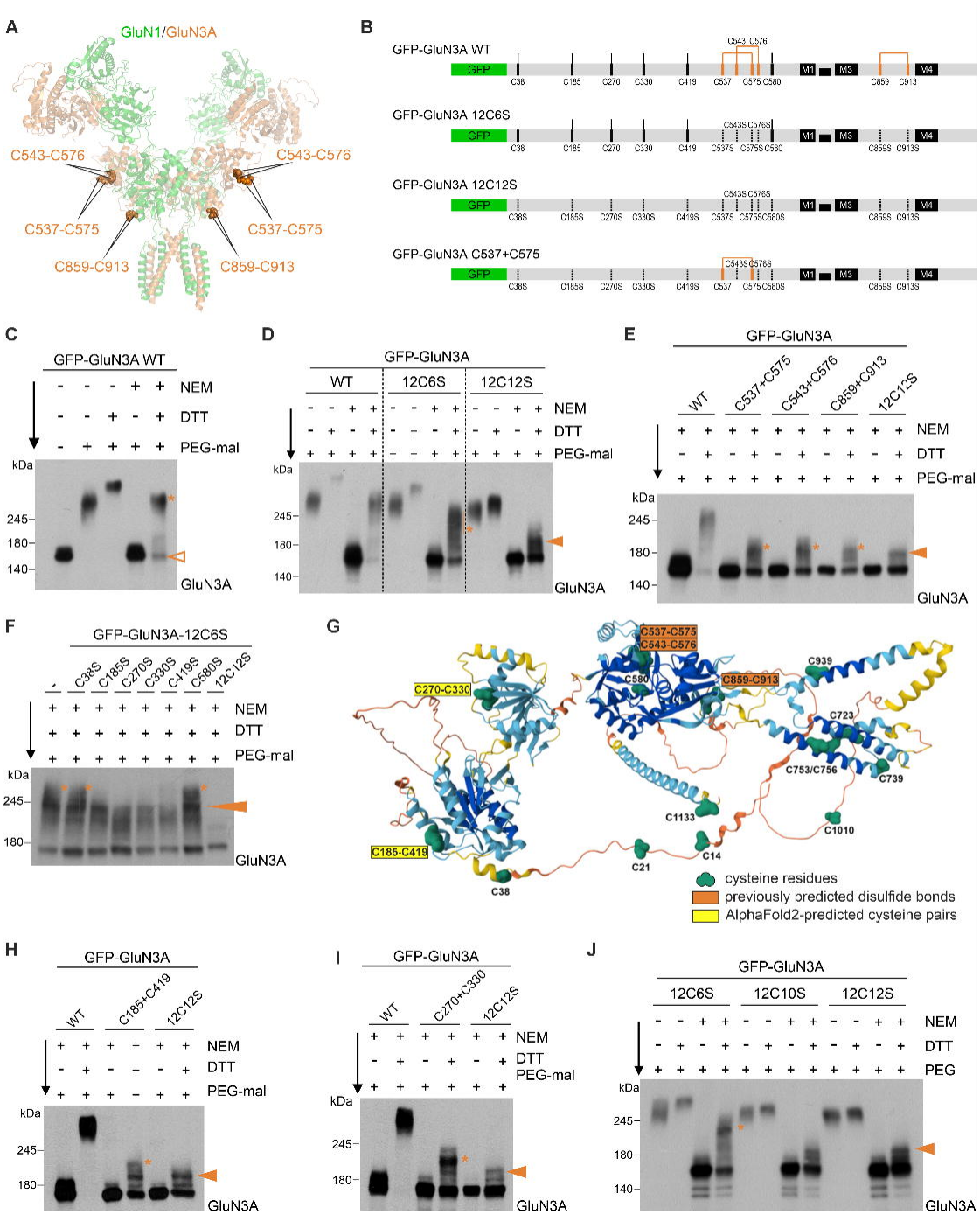
GluN3A contains five extracellular disulfide bonds, including two newly identified and three previously reported bonds. (A) The structural model of the NMDAR, composed of GluN1 (green) and GluN3A (orange) subunits (PDB: 8USX). Cysteine residues predicted to form disulfide bonds within the GluN3A subunit are labeled in orange. (B) Schematic representation of the WT GFP-GluN3A subunit and cysteine-to-serine GFP-GluN3A constructs designed to disrupt individual disulfide bonds. The positions of extracellular cysteine residues are indicated, with each predicted disulfide bond shown by a solid color-matched line and substituted cysteine residues marked by dashed lines. (C) Representative western blot showing the migration pattern of the WT GFP-GluN3A subunit in HEK293T cells after sequential NEM-DTT-PEG-mal treatment. The asterisk marks the electrophoretic mobility shift resulting from disulfide-bond reduction followed by PEG-mal labeling, whereas the open arrowhead reflects incomplete PEG-mal labeling. An uncropped western blot image is provided in the Supplementary Information (Fig. S1G). (D) Gel migration patterns of WT and mutated GFP-GluN3A subunits lacking extracellular disulfide bonds following NEM-DTT-PEG-mal treatment. The WT GFP-GluN3A subunit showed a major DTT-dependent PEG-mal mobility shift, whereas the GFP-GluN3A-12C6S subunit migrated more slowly than the GFP-GluN3A-12C12S subunit. The asterisk indicates species with PEG-mal-labeled cysteine residues released by reduction of additional extracellular disulfide bonds, and the arrowhead indicates species lacking these extracellular disulfide-bond-forming cysteine residues. An uncropped western blot image is provided in the Supplementary Information (Fig. S1H). (E) Representative western blots showing the migration patterns of WT GFP-GluN3A and the indicated C+C subunits following NEM-DTT-PEG-mal treatment. The asterisk marks PEG-mal-labeled C+C subunits; the arrowhead marks the GFP-GluN3A-12C12S subunit lacking PEG-mal labeling. An uncropped western blot image is provided in the Supplementary Information (Fig. S1I). (F) Gel migration patterns of WT and mutated GFP-GluN3A subunits lacking extracellular cysteine residues following NEM-DTT-PEG-mal treatment. The asterisk marks the electrophoretic mobility shift resulting from disulfide-bond reduction followed by PEG-mal labeling, whereas the arrowhead indicates species lacking these extracellular disulfide-bond-forming cysteine residues. An uncropped western blot image is provided in the Supplementary Information (Fig. S1J). (G) AlphaFold2 structural model predicting two additional extracellular disulfide bonds, C185-C419 and C270-C330, in the GluN3A subunit. Amino acid numbering is based on the *Rattus norvegicus* Grin3a sequence (GenBank accession number: NM_138546.2). (H, I) Representative western blots showing the migration patterns of GFP-GluN3A C185+C419 (H) and C270+C330 (I) subunits following NEM–DTT–PEG-mal treatment. The asterisk marks PEG-mal-labeled C+C subunits, whereas the arrowhead marks the GFP-GluN3A-12C12S subunit lacking PEG-mal labeling. Uncropped western blot images are provided in the Supplementary Information (Fig. S1K–L). (J) Gel migration patterns of WT and mutated GFP-GluN3A subunits lacking extracellular cysteine residues following NEM-DTT-PEG-mal treatment. The asterisk indicates PEG-mal-labeled species corresponding to reduced extracellular disulfide bonds, whereas the arrowhead indicates species with PEG-mal-labeled non-extracellular cysteine residues. An uncropped western blot image is provided in the Supplementary Information (Fig. S1M).

In contrast to the GluN2A and GluN2B subunits, the GFP-GluN3A-12C6S subunit migrated more slowly than the GFP-GluN3A-12C12S subunit following NEM-DTT-PEG-mal treatment (Fig. 6D, asterisk vs. arrowhead; Fig. S1H). This result indicated that additional extracellular disulfide bonds were present in the GluN3A subunit beyond the three previously reported cysteine pairs. The three previously reported extracellular disulfide bonds were confirmed using GFP-GluN3A C+C constructs, each retaining one predicted cysteine pair. Following NEM-DTT-PEG-mal treatment, each GFP-GluN3A C+C construct exhibited slower migration than the GFP-GluN3A-12C12S subunit (Fig. 6E, asterisks vs. arrowhead; Fig. S1I), confirming formation of the C537-C575, C543-C576, and C859-C913 bonds.

The cysteine residues forming the additional GluN3A disulfide bonds were then identified by individually substituting each of the six remaining extracellular cysteine residues with serine residues in the GFP-GluN3A-12C6S background. NEM-DTT-PEG-mal analysis revealed that the GFP-GluN3A-C185S, GFP-GluN3A-C270S, GFP-GluN3A-C330S, and GFP-GluN3A-C419S subunits migrated faster than the GFP-GluN3A-12C6S, GFP-GluN3A-C38S, and GFP-GluN3A-C580S subunits (Fig. 6F, asterisks vs. arrowhead; Fig. S1J), suggesting that the C185, C270, C330, and C419 residues participate in additional disulfide-bond formation. AlphaFold2 structural modeling predicted two cysteine pairs, C185-C419 and C270-C330, positioned in close structural proximity (Fig. 6G). To experimentally validate these predictions, we generated two GFP-GluN3A C+C constructs that retain either the C185+C419 or the C270+C330 pair. Following NEM-DTT-PEG-mal treatment, both C+C constructs migrated more slowly than the GFP-GluN3A-12C12S subunit (Fig. 6H–I, asterisk vs. arrowhead; Fig. S1K–L), confirming formation of the C185-C419 and C270-C330 bonds. Finally, the GFP-GluN3A-12C10S subunit, in which all cysteine residues forming the five extracellular disulfide bonds were substituted with serine residues, showed similar electrophoretic mobility to the GFP-GluN3A-12C12S subunit following NEM-DTT-PEG-mal treatment (Fig. 6J, arrowhead in lanes 8 vs. 12; Fig. S1M). Thus, no additional extracellular disulfide bonds were detected beyond these five cysteine pairs in the GluN3A subunit.

### GluN3A disulfide bonds are required for efficient NMDAR surface delivery

Surface labeling then linked the disruption of confirmed GluN3A disulfide bonds to surface delivery. WT or mutant GluN1-4a/GFP-GluN3A receptors, in which cysteine residues forming individual disulfide bonds were substituted with serine residues, were expressed in HEK293T cells (Fig. 7A). Immunofluorescence labeling with an anti-GFP antibody revealed that disruption of the C185-C419, C270-C330, C537-C575, or C543-C576 disulfide bond reduced NMDAR surface expression, whereas disruption of the C859-C913 disulfide bond did not alter surface expression compared with WT receptors. Disruption of the two newly identified disulfide bonds, C185-C419 and C270-C330, produced the strongest reduction (Fig. 7B). These data indicated that four GluN3A disulfide bonds, particularly the two newly identified bonds, contributed to efficient surface delivery of GluN1/GluN3A receptors, whereas the C859-C913 bond was not required for this process under these experimental conditions.

**Figure 7.**
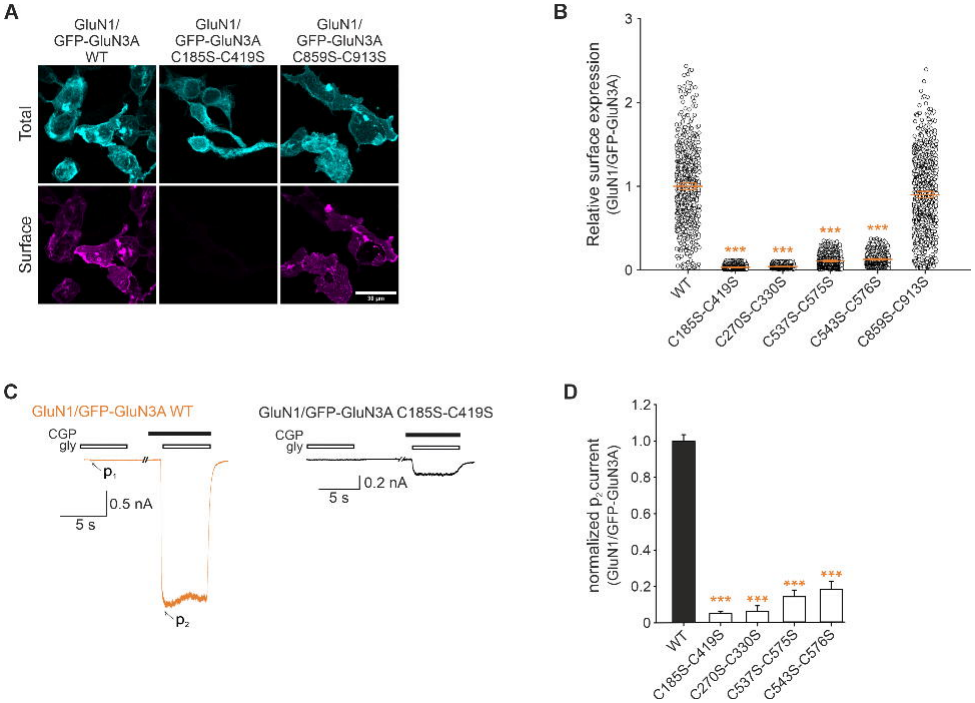
Specific GluN3A disulfide bonds support efficient NMDAR surface delivery. (A) Representative images of HEK293T cells co-expressing WT or mutated GFP-GluN3A subunits together with the GluN1-4a subunit (indicated as GluN1 in the figure). Total and surface GFP-GluN3A signals (top and bottom rows, respectively) were labeled using an anti-GFP antibody 24 h after transfection. (B) Quantification of relative surface expression of NMDARs composed of WT or mutated GFP-GluN3A subunits co-expressed with the GluN1-4a subunit, measured by fluorescence microscopy. Kruskal–Wallis one-way ANOVA on ranks, *H* = 2614.639, df = 5, *p* < 0.001; Dunn’s post hoc test: \*\*\**p <* 0. for C185S-C419S, C270S-C330S, C537S-C575S, and C543S-C576S vs. WT. Data points represent individual cells (*n* ≥ 426), and the orange box plot represents the mean ± SEM. Statistical analysis is provided in the Supplementary Information (Tables S11A–S11B). (C) Representative whole-cell voltage-clamp recordings from HEK293T cells expressing GluN1-4a/GFP-GluN3A WT or GluN1-4a/GFP-GluN3A-C185S-C419S receptors showing glycine-induced responses unmasked by CGP-78608. CGP-78608 (0.5 µM, black bar) was pre-applied and co-applied with 100 μM glycine (gly; empty bar). The mark p_1_ indicates the peak current response in glycine alone, while p_2_ indicates the peak current response in the presence of both glycine and CGP-78608. (D) Summary of peak current amplitudes evoked by 100 μM glycine in the presence of 0.5 μM CGP-78608 (p_2_) for NMDARs composed of the GluN1-4a subunit co-expressed with WT or mutated GluN3A subunits. Values were normalized to the WT p_2_ peak current response. All groups passed the Shapiro–Wilk normality test. One-way ANOVA, *F*(4, 18) = 133.466, p < 0.001; Tukey’s post hoc test: \*\*\**p* < 0.001 for all mutant NMDARs vs. WT. Data are presented as mean ± SEM; *n* ≥ 4 cells.

Functional characterization was focused on the GluN3A disulfide-bond-mutated constructs that had not been analyzed previously, because GluN1-4a/GFP-GluN3A-C859S-C913S receptors were already characterized in an earlier study [27]. HEK293T cells expressing GluN1-4a/GFP-GluN3A-C185S-C419S, GluN1-4a/GFP-GluN3A-C270S-C330S, GluN1-4a/GFP-GluN3A-C537S-C575S, or GluN1-4a/GFP-GluN3A-C543S-C576S receptors did not exhibit detectable current responses (>50 pA) to glycine applied in the range of 30-10,000 µM, consistent with their low surface expression. Application of 500 nM CGP-78608, which enhances GluN1/GluN3A receptor current responses [27], revealed glycine-induced currents in HEK293T cells expressing all tested mutant receptors (Fig. 7C). Analyzed peak current amplitudes remained lower than those observed for WT GluN1-4a/GFP-GluN3A receptors (Fig. 7D). These results indicated that disruption of individual GluN3A disulfide bonds did not completely prevent assembly of functional GluN1/GluN3A receptors, but it strongly limited their detectable function under standard recording conditions, most likely because of impaired surface delivery. Together, these biochemical, imaging, and electrophysiological data demonstrated that the GluN3A subunit contains five extracellular disulfide bonds, including the newly identified C185-C419 and C270-C330 pairs. Among these, the C185-C419, C270-C330, C537-C575, and C543-C576 bonds supported efficient NMDAR surface delivery.

### Synchronized ER release reveals impaired early trafficking of GluN3A disulfide-bond-mutated constructs in hippocampal neurons

The ARIAD-GFP-GluN3A construct provided a synchronized ER-release system for analyzing early trafficking of GluN3A-containing NMDARs in cultured hippocampal neurons (Fig. 8A). AL addition increased the surface expression of the WT ARIAD-GFP-GluN3A construct between 30 and 120 min, whereas surface expression remained comparable between 120 and 180 min. No surface expression was detected under control conditions in the absence of AL (0 min; Fig. 8B). Based on this time course, 120 min after AL addition was selected for comparison of WT and mutated ARIAD-GFP-GluN3A constructs. Disruption of the C185-C419, C270-C330, C537-C575, or C543-C576 disulfide bond significantly reduced surface expression after AL-induced ER release, with the strongest reduction observed for constructs lacking the two newly identified disulfide bonds, C185-C419 and C270-C330. In contrast, disruption of the C859-C913 disulfide bond did not reduce ARIAD-GFP-GluN3A surface expression compared with WT (Fig. 8C–D), consistent with the pattern observed for overexpressed GluN1-4a/GFP-GluN3A receptors in HEK293T cells (Fig. 7B). Because our previous work demonstrated strong co-localization of WT ARIAD-GluN1-1a/GluN3A receptors with Golgi apparatus (GA) structures 30 min after AL addition [19], we assessed GA co-localization of WT and mutated ARIAD-GFP-GluN3A constructs at 0 and 30 min after AL addition using an anti-GM130 antibody (Fig. 8E). Unlike WT ARIAD-GFP-GluN3A, constructs lacking the C185-C419, C270-C330, C537-C575, or C543-C576 bonds showed little or no co-localization with GA structures 30 min after AL addition. In contrast, the C859S-C913S construct retained GA co-localization that was not significantly different from WT. In the absence of AL, all ARIAD-GFP-GluN3A constructs showed low co-localization with GA structures (Fig. 8F). Together, the surface-expression and GA co-localization data indicated that disruption of four GluN3A disulfide bonds impaired early trafficking, whereas the C859-C913 bond-disrupted construct behaved similarly to WT in these ARIAD-based assays.

**Figure 8.**
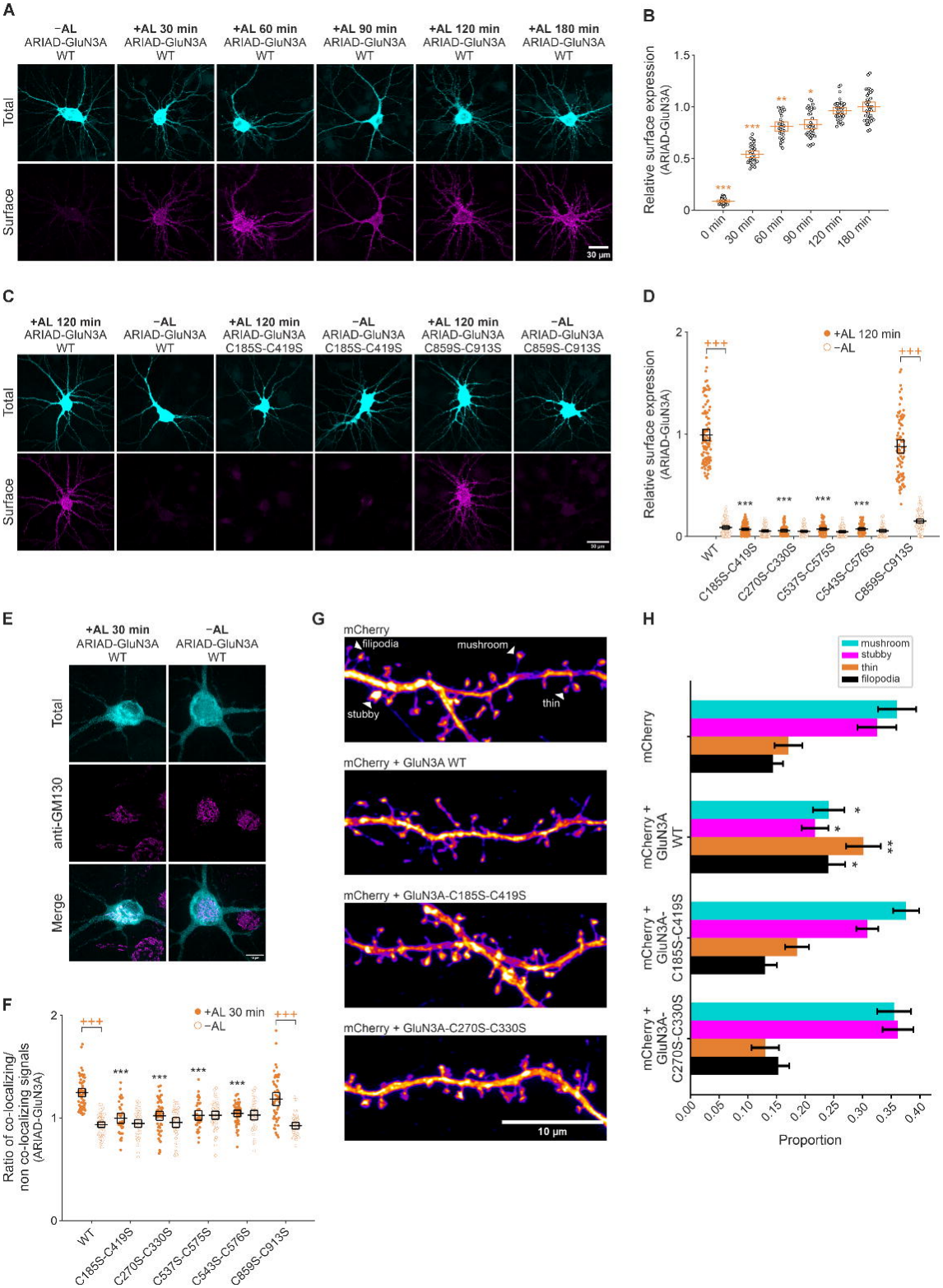
Newly identified GluN3A disulfide bonds are required for efficient early trafficking and GluN3A-dependent restriction of dendritic spine maturation. (A) Representative images of cultured hippocampal neurons (DIV21) expressing the ARIAD-GFP-GluN3A subunit (indicated as ARIAD-GluN3A in the figure) in the absence or presence (30, 60, 90, 120 or 180 min) of AL. Total and surface ARIAD-GFP-GluN3A signals (top and bottom rows, respectively) were detected using an anti-GFP antibody 24 h after transfection. (B) Quantification of relative surface expression of NMDARs containing the ARIAD-GFP-GluN3A subunit in hippocampal neurons at indicated time points. Kruskal–Wallis one-way ANOVA on ranks, *H* = 159.508, df = 5, *p* < 0.001; Dunn’s post hoc test: \**p <* 0.050, \*\**p <* 0.010 and \*\*\**p <* 0.001 for indicated time points vs. 180 min. Data points represent individual cells (*n* ≥ 32), and the orange box plot represents mean ± SEM. Statistical analysis is provided in Supplementary Information (Tables S12A–S12B). (C) Representative images of hippocampal neurons (DIV21) expressing WT or mutated ARIAD-GFP-GluN3A subunits in the presence (120 min) or absence of AL. Total and surface ARIAD-GFP-GluN3A signals (top and bottom rows, respectively) were detected using an anti-GFP antibody 24 h after transfection. (D) Quantification of relative surface expression of NMDARs containing WT or mutated ARIAD-GFP-GluN3A subunits in hippocampal neurons in the presence (120 min) or absence of AL. Two-way ANOVA revealed significant effects of mutation, *F*(5, 831) = 169.13, *p* < 0.001, and AL treatment, *F*(1, 831) = 163.26, *p* < 0.001. Post hoc Tukey’s test: \*\*\**p* < 0.001 for C185S-C419S, C270S-C330S, C537S-C575S, and C543S-C576S vs. WT in the presence of AL; +++*p* < 0.001 for comparisons between the absence and presence of AL. Data points represent individual segments (*n* ≥ 61), and the black box shows the mean ± SEM. Statistical analysis is provided in Supplementary Information (Tables S13A–S13C). (E) Representative images of hippocampal neurons (DIV21) expressing ARIAD-GFP-GluN3A subunit in the presence (30 min) or absence of AL. Total ARIAD-GFP-GluN3A signal detected using an anti-GFP antibody (top), Golgi apparatus (GA) structures labeled using an anti-GM130 antibody (middle), and merged images (bottom) are shown. (F) Quantification of the ratio between the average ARIAD-GFP-GluN3A signal intensity co-localized with GM130 and the average ARIAD-GFP-GluN3A signal intensity outside GM130-positive regions, calculated for WT or mutated ARIAD-GFP-GluN3A subunits in the presence (30 min) or absence of AL. Two-way ANOVA revealed significant effects of mutation, *F*(5, 539) = 7.37, p < 0.001, and AL treatment, *F*(1, 539) = 77.80, *p* < 0.001. Post hoc Tukey’s test: \*\*\**p* < 0.001 for C185S-C419S, C270S-C330S, C537S-C575S, and C543S-C576S vs. WT in the presence of AL; +++p < 0.001 for comparisons between the absence and presence of AL. Data points represent individual neurons (*n* ≥ 34), and the black box shows the mean ± SEM. Statistical analysis is provided in Supplementary Information (Table S14A–S14C). (G) Representative images of hippocampal neurons (DIV21) expressing mCherry alone or together with GFP-GluN3A WT, GFP-GluN3A-C185S-C419S, or GFP-GluN3A-C270S-C330S subunits. The cytoplasmic mCherry signal was enhanced using an anti-mCherry antibody 48 h after transfection. The indicated dendritic spine types, including mushroom, stubby, thin spines, and filopodia, are marked with arrows. (H) Percentage distribution of dendritic spine types under the indicated conditions (*n* ≥ 15). One-way ANOVA was performed separately for each dendritic spine type: mushroom (*F*(3, 58) = 4.23, *p* = 0.009), stubby (*F*(3, 58) = 5.13, *p* = 0.003), thin (*F*(3, 58) = 8.54, *p* < 0.001) and filopodia (*F*(3, 58) = 5.05, *p* = 0.004); post hoc Tukey’s test: \**p* < 0.050 and \*\**p* < 0.010 for comparisons with mCherry or between WT and mutated GluN3A subunits. Statistical analysis is provided in Supplementary Information (Tables S15A–S15D).

### Newly identified GluN3A disulfide bonds are required for GluN3A-dependent restriction of dendritic spine maturation

The WT GluN3A subunit has been shown to restrict dendritic spine maturation [30]. To determine whether the newly identified GluN3A disulfide bonds are required for this morphological effect, cultured hippocampal neurons were co-transfected with mCherry and either WT GFP-GluN3A, GFP-GluN3A-C185S-C419S, or GFP-GluN3A-C270S-C330S subunits. Dendritic spine morphology was analyzed after labeling with anti-mCherry and anti-GFP antibodies, and mCherry-labeled dendritic spines were classified as mushroom, stubby, thin, or filopodia as described in the Methods section (Fig. 8G). Consistent with previous studies [30, 41], overexpression of the WT GFP-GluN3A subunit decreased the proportion of mushroom and stubby spines and increased the proportion of thin spines and filopodia. In contrast, neurons expressing GFP-GluN3A-C185S-C419S or GFP-GluN3A-C270S-C330S subunits exhibited a dendritic spine-type distribution similar to that observed under control conditions with mCherry alone (Fig. 8H). These data indicated that disruption of the newly identified GluN3A disulfide bonds prevented the GluN3A subunit from exerting its effect on dendritic spine maturation, likely due to inefficient early trafficking.

## Discussion

Because the NEM-DTT-PEG-mal assay was performed after cell lysis, PEG-mal labeling could also detect cysteine residues outside the extracellular disulfide-bond-forming pairs, including cysteine residues located in intracellular regions. We therefore interpreted the biochemical data by comparing WT subunits with constructs lacking defined extracellular cysteine pairs and with C+C constructs retaining individual cysteine pairs. This strategy allowed us to assign the major DTT-dependent mobility shifts to specific extracellular disulfide bonds while avoiding overinterpretation of additional slower-migrating or incompletely labeled protein species.

Four disulfide bonds have previously been proposed in both the GluN2A subunit (C87-C320, C429-C455, C436-C456, and C745-C800) and the GluN2B subunit (C86-C321, C429-C456, C436-C457, and C746-C801), mainly based on structural data, sequence similarity to the GluN1 subunit, and selected functional studies [20, 21, 42]. Our data provided comprehensive biochemical evidence for the presence of all four proposed GluN2A and GluN2B disulfide bonds. The GluN3A subunit has remained less well characterized. Previous studies identified or proposed three disulfide bonds in this subunit, C537-C575, C543-C576, and C859-C913, based mainly on structural analysis of isolated GluN3 LBDs, sequence similarity among GluN subunits, and functional data [27]. Our biochemical findings supported the presence of these previously described GluN3A disulfide bonds and further revealed two additional GluN3A disulfide bonds, C185-C419 and C270-C330. These results highlight the limitations of prediction-based approaches and underscore the importance of experimentally validating individual disulfide bonds, particularly for receptor subtypes such as GluN1/GluN3A receptors, for which high-resolution structural information remains limited [26, 43]. Together with our recent biochemical confirmation of four GluN1 disulfide bonds [19], the present data show that multiple disulfide bonds are conserved across GluN1, GluN2A, GluN2B, and GluN3A subunits. This conservation suggests that disulfide-bond formation is an important determinant of NMDAR regulation.

Disruption of individual GluN2A and GluN2B disulfide bonds reduced NMDAR surface expression, indicating that disulfide-bond formation is important for efficient early trafficking. This was consistent with our recent study on the GluN1 subunit [19]. Importantly, homologous disulfide-bond disruptions in the GluN2A and GluN2B subunits produced broadly similar effects on receptor surface expression in both HEK293T cells and cultured hippocampal neurons. This supported a shared role of these conserved cysteine pairs in early trafficking of GluN1/GluN2 receptors and argued against a cell-type-specific effect. Our ARIAD-based experiments showed reduced surface delivery of mutant GluN1/GluN2A and GluN1/GluN2B receptors, further supporting the conclusion that disruption of specific GluN2 disulfide bonds impairs early NMDAR trafficking.

Despite the strong effect of disulfide-bond disruption on early trafficking of GluN1/GluN2 receptors, its impact on receptor function was more modest. The GluN2A C87-C320 disulfide bond is of particular interest because its disruption by individual cysteine-to-alanine substitutions was previously reported to impair GluN2A ATD homodimerization without affecting receptor surface expression in HEK293 cells or hippocampal neurons [20]. In contrast, our simultaneous serine substitution of C87 and C320 residues reduced surface expression. This disulfide bond has also been functionally investigated previously in recombinant GluN1/GluN2A receptors expressed in *Xenopus* oocytes [14]. Whereas we found that simultaneous serine substitution increased the EC_50_ value for L-glutamate without affecting glycine sensitivity, the earlier study reported that simultaneous alanine substitution decreased the EC_50_ values for both NMDA and glycine. These differences likely arise from variations in the mutagenesis strategy, agonist application, recording conditions, and expression system. For the remaining receptors lacking individual GluN2A and GluN2B disulfide bonds, no prior functional data were available. Our data indicated that disruption of GluN2 disulfide bonds can alter GluN1/GluN2A and GluN1/GluN2B receptor function in a bond- and subunit-specific manner, but these functional changes do not simply correlate with the degree of surface expression.

To extend our analysis toward clinical relevance, we examined disease-associated variants affecting cysteine residues forming GluN2 disulfide bonds, namely GluN2A-C436R, GluN2B-C436R, and GluN2B-C456Y. All three variants strongly reduced surface expression of GluN1/GluN2 receptors, consistent with previous reports showing their impaired receptor expression and/or forward trafficking [22, 24, 25]. In our experiments, none of the NMDARs carrying these variants produced detectable current responses in HEK293T cells, in agreement with their markedly reduced surface expression. Previous studies have reported partially different functional outcomes for these variants. For the GluN2A-C436R variant, Addis *et al.* reported no detectable current responses in HEK293T cells, whereas Swanger *et al.* detected small current responses in HEK293T cells and *Xenopus* oocytes, allowing estimation of EC_50_ values for L-glutamate and glycine [22, 25]. Similarly, Swanger *et al.* reported altered agonist sensitivity for GluN1/GluN2B-C456Y receptors, despite strongly reduced current amplitudes and surface receptor levels. For the GluN2B-C436R variant, current responses were either absent or extremely small, consistent with a severe impairment of NMDAR biogenesis and forward trafficking [24, 25]. These differences between studies likely reflect diminished surface expression of the mutant receptors, which makes functional detection sensitive to experimental conditions. Importantly, the effects of these disease-associated variants were consistent with our findings for the corresponding double-serine-mutated GluN2 constructs. The *in vivo* consequences of such defects are likely to depend on the affected GluN2 subunit, developmental stage, brain region, and NMDAR subtype composition. Reduced surface expression of GluN2A-containing NMDARs may contribute to phenotypes related to impaired synaptic signaling, whereas impaired trafficking of GluN2B-containing NMDARs could be particularly relevant during early development [44–46]. Because patients carrying these variants present with different clinical phenotypes, future studies using appropriate cellular and animal models will be required to determine how disruption of individual GluN2 disulfide bonds contributes to disease mechanisms.

Our findings on the GluN3A subunit revealed both conserved and GluN3A-specific roles of disulfide bonds in NMDAR trafficking. In our previous study on the GluN1 subunit, disruption of individual disulfide bonds, including C420-C454, C436-C455, and C744-C798, reduced both GA co-localization and surface expression of NMDARs [19]. Homologous mutations disrupting the GluN3A C537-C575 and C543-C576 bonds, corresponding to the GluN1 C420-C454 and C436-C455 bonds, respectively, strongly reduced surface expression and showed little or no detectable GA co-localization after synchronized ER release. In contrast, disruption of the GluN3A C859-C913 bond, homologous to the GluN1 C744-C798 bond, did not reduce surface expression and GA co-localization, indicating that the GluN3A C859-C913 conserved bond was less critical for early trafficking. In addition to these conserved bonds, we identified two GluN3A-specific disulfide bonds, C185-C419 and C270-C330, that have no direct counterparts in the GluN1 subunit. Disruption of either newly identified bond led to a profound reduction in the surface expression of GluN1/GluN3A receptors and strongly impaired GA co-localization after ARIAD-mediated ER release. Consistent with this trafficking defect, HEK293T cells expressing GluN1/GluN3A-C185S-C419S or GluN1/GluN3A-C270S-C330S receptors did not show detectable glycine-induced current responses until CGP-78608 was applied [27], indicating that at least a fraction of these mutant receptors can assemble into functional heterotetramers.

Overexpression of the WT GluN3A subunit restricted dendritic spine maturation, resulting in a lower proportion of mature mushroom and stubby spines and a higher proportion of immature thin spines and filopodia, consistent with previous studies [19, 30, 41]. In contrast, overexpression of GluN3A-C185S-C419S or GluN3A-C270S-C330S subunits did not reproduce this effect, consistent with the markedly reduced surface expression and impaired early trafficking of these mutated GluN3A subunits.

Although we did not identify disease-associated variants affecting cysteine residues in the GluN3A subunit in currently available public databases, such variants may be identified in the future. Based on our data, such variants would be expected to affect early NMDAR trafficking, particularly if they disrupt the newly identified C185-C419 or C270-C330 bonds. Such molecular defects could also be relevant to CNS disorders and developmental processes linked to altered GluN3A regulation, including schizophrenia-related phenotypes [47], myelination [5, 48], neuronal development, dendritic spine maturation, glutamatergic synaptic development and plasticity [49–51].

## Abbreviations

AL: ARIAD ligand
ATD: amino-terminal domain
BSA: bovine serum albumin
CNS: central nervous system
CTD: C-terminal domain
DIV: days *in vitro*
DMSO: dimethyl sulfoxide
DTT: dithiothreitol
EBSS: Earle’s balanced salt solution
EC_50_: half-maximal effective concentration
ECL: enhanced chemiluminescence
EDTA: ethylenediaminetetraacetic acid
ER: endoplasmic reticulum
FBS: fetal bovine serum
GA: Golgi apparatus
GFP: green fluorescent protein
HEK293T: human embryonic kidney 293T
HRP: horseradish peroxidase
LBD: ligand-binding domain
MEM: minimal essential medium
NEM: N-ethylmaleimide
NMDAR: N-methyl-D-aspartate receptor
PBS: phosphate-buffered saline
PEG-mal: methoxypolyethylene glycol maleimide
PFA: paraformaldehyde
Po: open probability
PVDF: polyvinylidene difluoride
RRID: Research Resource Identifier (see scicrunch.org)
SDS-PAGE: sodium dodecyl sulfate-polyacrylamide gel electrophoresis
SEM: standard error of the mean
WT: wild type
YFP: yellow fluorescent protein.

## Acknowledgments

We acknowledge the Microscopy Service Center of the Institute of Experimental Medicine CAS, supported by the Ministry of Education, Youth and Sports of the Czech Republic (LM2023050; Czech-Bioimaging), and thank our lab technician Alena Pakhomova for technical support.

## Statements and Declarations

### Author Contributions

All authors contributed to the study conception and design. Molecular constructs were prepared by P.Z., J.N. and S.L. HEK293T cells were prepared by A.M. and J.N., and primary hippocampal neurons were prepared by P.Z. Biochemical experiments were performed by S.L. and Y.H.S. Microscopy experiments were performed by P.Z., and microscopy data were analyzed by P.Z. and J.D. with assistance from S.K. Electrophysiological recordings were performed by J.N., M.K., A.M., and M.L. The first draft of the manuscript was written by P.Z., M.H., and Y.H.S. Figures were prepared by P.Z. All authors commented on previous versions of the manuscript. All authors read and approved the final manuscript.

### Data Availability

The data supporting the findings of this study have been deposited in Zenodo and are available at https://doi.org/10.5281/zenodo.21775919.

### Ethics approval

All animal experiments were performed in accordance with the ARRIVE guidelines and the European Commission Council Directive 2010/63/EU for animal testing. No specific ethical approval was required for tissue collection under institutional and national regulations.

### Consent to participate

Not applicable, as this study did not involve human participants.

### Consent to publish

Not applicable, as this study did not involve human participants or identifiable personal data.

