## Supplementary materials for "The role of GluN2 and GluN3A disulfide bonds in early trafficking of NMDA receptors"

Martin Horak, Department of Neurochemistry, Institute of Experimental Medicine of the Czech Academy of Sciences, Videnska 1083, 14200 Prague, Czech Republic; phone: +420241063623; e-mail: martin.horak@iem.cas.cz; ORCID: 0000-0002-4359-051X

Young Ho Suh, Department of Biomedical Sciences, Seoul National University College of Medicine, 103 Daehak-ro, Jongno-gu, Seoul 03080, South Korea; phone: +82-2-3668-7611; e-mail: suhyho@snu.ac.kr; ORCID: 0000-0003-3979-1615

**Figure S1. Complete western blots corresponding to the biochemical analysis of GluN2A, GluN2B, and GluN3A disulfide bonds**

(A–C) Complete western blots corresponding to Fig. 1D–F, showing the migration patterns of WT and mutated GFP-GluN2A subunits following NEM-DTT-PEG-mal treatment. Red boxes indicate the regions displayed in the corresponding main figures.

(D–F) Complete western blots corresponding to Fig. 3C–E, showing the migration patterns of WT and mutated GFP-GluN2B subunits following NEM-DTT-PEG-mal treatment. Red boxes indicate the regions displayed in the corresponding main figures.

(G–M) Complete western blots corresponding to Fig. 6C–F and H–J, showing the migration patterns of WT and mutated GFP-GluN3A subunits following NEM-DTT-PEG-mal treatment. Red boxes indicate the regions displayed in the corresponding main figures.

**Figure S1**

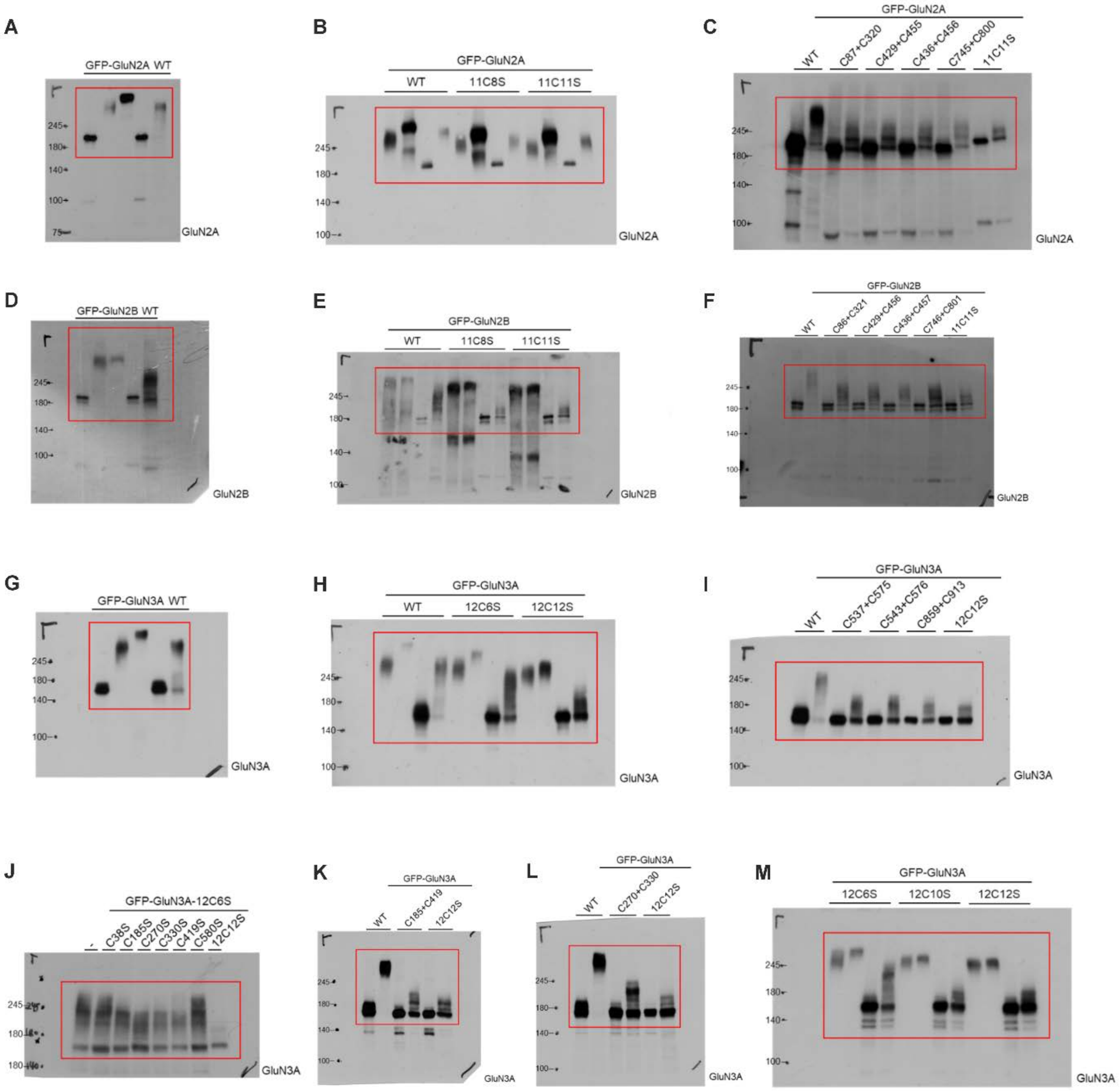

**Figure S2. Functional changes in GluN1/GluN2A receptors lacking individual GluN2A disulfide bonds do not simply correlate with their surface expression**

(A) Correlation between relative surface expression and $EC_{50}$ values for L-glutamate in NMDARs composed of WT or mutated GFP-GluN2A subunits together with the GluN1-4a subunit. Data were fitted by linear regression (r = -0.72, $p$ = 0.285, $R^2$ = 0.51).

(B) Correlation between relative surface expression and $EC_{50}$ values for glycine in NMDARs composed of WT or mutated GFP-GluN2A subunits together with the GluN1-4a subunits. Data were fitted by linear regression (r = -0.76, $p$ = 0.242, $R^2$ = 0.57).

(C) Correlation between relative surface expression and $P_o$ values in NMDARs composed of WT or mutated GFP-GluN2A subunits together with the GluN1-4a subunits. Data were fitted by linear regression (r = -0.41, $p$ = 0.593, $R^2$ = 0.17).

**Figure S2**

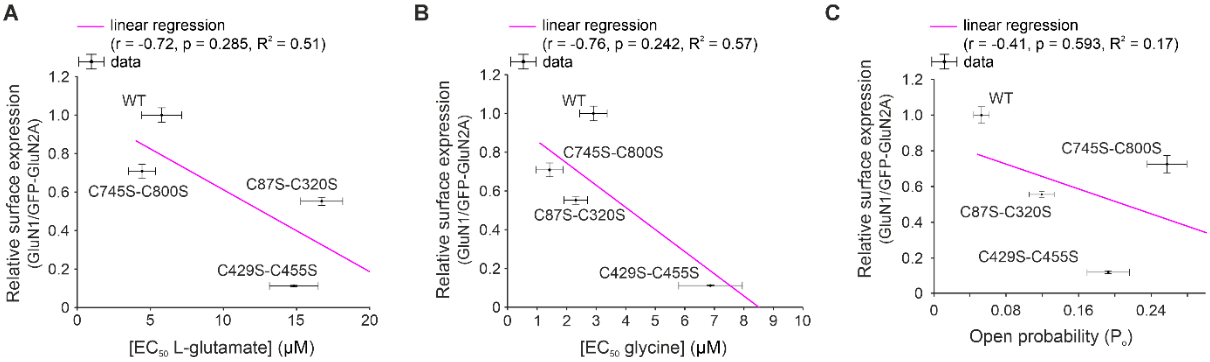

**Table S1A. Shapiro–Wilk normality test for the Fig. 2B dataset**

| Construct | n | Shapiro–Wilk W | $p$-value | Normality |
|---|---|---|---|---|
| GFP-GluN2A WT | 392 | 0.983 | $p < 0.001$ | failed |
| GFP-GluN2A C87S-C320S | 515 | 0.957 | $p < 0.001$ | failed |
| GFP-GluN2A C429S-C455S | 550 | 0.910 | $p < 0.001$ | failed |
| GFP-GluN2A C436S-C456S | 478 | 0.935 | $p < 0.001$ | failed |
| GFP-GluN2A C745S-C800S | 448 | 0.916 | $p < 0.001$ | failed |

**Table S1B. Statistical analysis of the Fig. 2B dataset**

| Comparison | Q | $p$-value | Significant |
|---|---|---|---|
| GFP-GluN2A WT vs. C87S-C320S | 7.602 | $p < 0.001$ | yes |
| GFP-GluN2A WT vs. C429S-C455S | 24.033 | $p < 0.001$ | yes |
| GFP-GluN2A WT vs. C436S-C456S | 33.734 | $p < 0.001$ | yes |
| GFP-GluN2A WT vs. C745S-C800S | 5.812 | $p < 0.001$ | yes |

*Kruskal–Wallis one-way ANOVA on ranks, $H = 1672.470$, $df = 4$, $p < 0.001$; Dunn's post hoc test mutant NMDARs versus WT.*

**Table S2A. Shapiro–Wilk normality test for the Fig. 2I dataset**

| Construct | n | Shapiro–Wilk W | $p$-value | Normality |
|---|---|---|---|---|
| GFP-GluN2A WT | 95 | 0.977 | $p = 0.098$ | passed |
| GFP-GluN2A C87S-C320S | 98 | 0.972 | $p = 0.035$ | failed |
| GFP-GluN2A C429S-C455S | 86 | 0.922 | $p < 0.001$ | failed |
| GFP-GluN2A C436S-C456S | 93 | 0.949 | $p = 0.001$ | failed |
| GFP-GluN2A C745S-C800S | 116 | 0.980 | $p = 0.082$ | passed |

**Table S2B. Statistical analysis of the Fig. 2I dataset**

| Comparison | Q | $p$-value | Significant |
|---|---|---|---|
| GFP-GluN2A WT vs. C87S-C320S | 5.329 | $p < 0.001$ | yes |
| GFP-GluN2A WT vs. C429S-C455S | 12.267 | $p < 0.001$ | yes |
| GFP-GluN2A WT vs. C436S-C456S | 15.301 | $p < 0.001$ | yes |
| GFP-GluN2A WT vs. C745S-C800S | 2.731 | $p = 0.025$ | yes |

*Kruskal–Wallis one-way ANOVA on ranks, $H = 344.987$, $df = 4$, $p < 0.001$; Dunn's post hoc test mutant NMDARs versus WT.*

**Table S3A. Shapiro–Wilk normality test for the Fig. 3F dataset**

| Construct | n | Shapiro–Wilk W | $p$-value | Normality |
|---|---|---|---|---|
| GFP-GluN2B WT | 660 | 0.920 | $p < 0.001$ | failed |
| GFP-GluN2B C86S-C321S | 586 | 0.888 | $p < 0.001$ | failed |
| GFP-GluN2B C429S-C456S | 419 | 0.942 | $p < 0.001$ | failed |
| GFP-GluN2B C436S-C457S | 521 | 0.934 | $p < 0.001$ | failed |
| GFP-GluN2B C746S-C801S | 627 | 0.894 | $p < 0.001$ | failed |

**Table S3B. Statistical analysis of the Fig. 3F dataset**

| Comparison | Q | $p$-value | Significant |
|---|---|---|---|
| GFP-GluN2B WT vs. C86S-C321S | 3.862 | $p < 0.001$ | yes |
| GFP-GluN2B WT vs. C429S-C456S | 27.785 | $p < 0.001$ | yes |
| GFP-GluN2B WT vs. C436S-C457S | 27.586 | $p < 0.001$ | yes |
| GFP-GluN2B WT vs. C746S-C801S | 9.754 | $p < 0.001$ | yes |

*Kruskal–Wallis one-way ANOVA on ranks, $H = 1359.490$, $df = 4$, $p < 0.001$; Dunn's post hoc test mutant NMDARs versus WT.*

**Table S4A. Shapiro–Wilk normality test for the Fig. 3K dataset**

| Construct | n | Shapiro–Wilk W | $p$-value | Normality |
|---|---|---|---|---|
| GFP-GluN2B WT | 115 | 0.990 | $p = 0.556$ | passed |
| GFP-GluN2B C86S-C321S | 95 | 0.997 | $p = 0.998$ | passed |
| GFP-GluN2B C429S-C456S | 90 | 0.926 | $p < 0.001$ | failed |
| GFP-GluN2B C436S-C457S | 86 | 0.937 | $p < 0.001$ | failed |
| GFP-GluN2B C746S-C801S | 104 | 0.984 | $p = 0.247$ | passed |

**Table S4B. Statistical analysis of the Fig. 3K dataset**

| Comparison | Q | $p$-value | Significant |
|---|---|---|---|
| GFP-GluN2B WT vs. C86S-C321S | 3.141 | $p = 0.007$ | yes |
| GFP-GluN2B WT vs. C429S-C456S | 14.692 | $p < 0.001$ | yes |
| GFP-GluN2B WT vs. C436S-C457S | 14.588 | $p < 0.001$ | yes |
| GFP-GluN2B WT vs. C746S-C801S | 4.743 | $p < 0.001$ | yes |

*Kruskal–Wallis one-way ANOVA on ranks, $H = 360.882$, $df = 4$, $p < 0.001$; Dunn's post hoc test mutant NMDARs versus WT.*

**Table S5A. Two-way ANOVA for the Fig. 4B dataset**

| Source | Sum Sq. | d.f. | Mean Sq. | F | Prob>F |
|---|---|---|---|---|---|
| Subunit | 67.378 | 4 | 16.8445 | 358.01 | $p < 0.001$ |
| AL | 44.822 | 1 | 44.8217 | 952.64 | $p < 0.001$ |
| Subunit x AL | 23.448 | 4 | 5.862 | 124.59 | $p < 0.001$ |
| Error | 57.260 | 1217 | 0.0471 | | |
| Total | 201.903 | 1226 | | | |

**Table S5B. Two-way ANOVA for the Fig. 4B dataset - comparison with WT under +AL conditions**

| Comparison | Lower limit | A-B | Upper limit | $p$-value | Significant |
|---|---|---|---|---|---|
| GFP-GluN2A WT vs. C87S-C320S | 0.292 | 0.379 | 0.465 | $p < 0.001$ | yes |
| GFP-GluN2A WT vs. C429S-C455S | 0.713 | 0.801 | 0.890 | $p < 0.001$ | yes |
| GFP-GluN2A WT vs. C436S-C456S | 0.882 | 0.970 | 1.059 | $p < 0.001$ | yes |
| GFP-GluN2A WT vs. C745S-C800S | 0.095 | 0.180 | 0.265 | $p < 0.001$ | yes |

**Table S5C. Two-way ANOVA for the Fig. 4B dataset - AL addition comparison (+AL vs. -AL)**

| Comparison | Lower limit | A-B | Upper limit | $p$-value | Significant |
|---|---|---|---|---|---|
| GFP-GluN2A WT +AL vs. -AL | 0.596 | 0.678 | 0.759 | $p < 0.001$ | yes |
| GFP-GluN2A C87S-C320S +AL vs. -AL | 0.528 | 0.620 | 0.711 | $p < 0.001$ | yes |
| GFP-GluN2A C429S-C455S +AL vs. -AL | -0.003 | 0.091 | 0.186 | $p = 0.070$ | no |
| GFP-GluN2A C436S-C456S +AL vs. -AL | -0.107 | -0.005 | 0.097 | $p = 1.000$ | no |
| GFP-GluN2A C745S-C800S +AL vs. -AL | 0.463 | 0.551 | 0.639 | $p < 0.001$ | yes |

**Table S6A. Two-way ANOVA for the Fig. 4C dataset**

| Source | Sum Sq. | d.f. | Mean Sq. | F | Prob>F |
|---|---|---|---|---|---|
| Subunit | 43.383 | 4 | 10.8456 | 114.14 | $p < 0.001$ |
| AL | 46.714 | 1 | 46.7137 | 491.62 | $p < 0.001$ |
| Subunit x AL | 38.555 | 4 | 9.6389 | 101.44 | $p < 0.001$ |
| Error | 94.260 | 992 | 0.0950 | | |
| Total | 242.300 | 1001 | | | |

**Table S6B. Two-way ANOVA for the Fig. 4C dataset - comparison with WT under +AL conditions**

| Comparison | Lower limit | A-B | Upper limit | *p*-value | Significant |
|---|---|---|---|---|---|
| GFP-GluN2B WT vs. C86S-C321S | 0.006 | 0.137 | 0.269 | $p = 0.030$ | yes |
| GFP-GluN2B WT vs. C429S-C456S | 0.870 | 1.002 | 1.134 | $p < 0.001$ | yes |
| GFP-GluN2B WT vs. C436S-C457S | 0.681 | 0.826 | 0.971 | $p < 0.001$ | yes |
| GFP-GluN2B WT vs. C746S-C801S | 0.033 | 0.161 | 0.289 | $p = 0.00185$ | yes |

**Table S6C. Two-way ANOVA for the Fig. 4C dataset - AL addition comparison (+AL vs. -AL)**

| Comparison | Lower limit | A-B | Upper limit | *p*-value | Significant |
|---|---|---|---|---|---|
| GFP-GluN2B WT +AL vs. -AL | 0.727 | 0.847 | 0.966 | $p < 0.001$ | yes |
| GFP-GluN2B C86S-C321S +AL vs. -AL | 0.552 | 0.702 | 0.852 | $p < 0.001$ | yes |
| GFP-GluN2B C429S-C456S +AL vs. -AL | -0.278 | -0.132 | 0.014 | $p = 0.145$ | no |
| GFP-GluN2B C436S-C457S +AL vs. -AL | -0.096 | 0.071 | 0.239 | $p = 1.000$ | no |
| GFP-GluN2B C746S-C801S +AL vs. -AL | 0.584 | 0.726 | 0.868 | $p < 0.001$ | yes |

**Table S7. Shapiro–Wilk normality test for the Fig. 5C dataset**

| Construct | n | Shapiro–Wilk W | *p*-value | Normality |
|---|---|---|---|---|
| GFP-GluN2A WT | 372 | 0.943 | $p < 0.001$ | failed |
| GFP-GluN2A C436R | 394 | 0.915 | $p < 0.001$ | failed |

**Table S8A. Shapiro–Wilk normality test for the Fig. 5D dataset**

| Construct | n | Shapiro–Wilk W | $p$-value | Normality |
|---|---|---|---|---|
| GFP-GluN2B WT | 378 | 0.917 | $p < 0.001$ | failed |
| GFP-GluN2B C436R | 398 | 0.880 | $p < 0.001$ | failed |
| GFP-GluN2B C456Y | 378 | 0.918 | $p < 0.001$ | failed |

**Table S8B. Statistical analysis of the Fig. 5D dataset**

| Comparison | Q | $p$-value | Significant |
|---|---|---|---|
| GFP-GluN2B WT vs. C436R | 23.582 | $p < 0.001$ | yes |
| GFP-GluN2B WT vs. C456Y | 19.951 | $p < 0.001$ | yes |

*Kruskal–Wallis one-way ANOVA on ranks, $H = 642.582$, $df = 2$, $p < 0.001$; Dunn's post hoc test mutant NMDARs versus WT.*

**Table S9. Shapiro–Wilk normality test for the Fig. 5F dataset**

| Construct | n | Shapiro–Wilk W | $p$-value | Normality |
|---|---|---|---|---|
| GFP-GluN2A WT | 149 | 0.981 | $p = 0.035$ | failed |
| GFP-GluN2A C436R | 82 | 0.953 | $p = 0.004$ | failed |

**Table S10A. Shapiro–Wilk normality test for the Fig. 5H dataset**

| Construct | n | Shapiro–Wilk W | $p$-value | Normality |
|---|---|---|---|---|
| GFP-GluN2B WT | 115 | 0.981 | $p = 0.093$ | passed |
| GFP-GluN2B C436R | 97 | 0.953 | $p = 0.002$ | failed |
| GFP-GluN2B C456Y | 94 | 0.963 | $p = 0.009$ | failed |

**Table S10B. Statistical analysis of the Fig. 5H dataset**

| Comparison | Q | $p$-value | Significant |
|---|---|---|---|
| GFP-GluN2B WT vs. C436R | 14.170 | $p < 0.001$ | yes |
| GFP-GluN2B WT vs. C456Y | 10.119 | $p < 0.001$ | yes |

*Kruskal–Wallis one-way ANOVA on ranks, $H = 217.941$, $df = 2$, $p < 0.001$; Dunn's post hoc test mutant NMDARs versus WT.*

**Table S11A. Shapiro–Wilk normality test for the Fig. 7B dataset**

| Construct | n | Shapiro–Wilk W | *p*-value | Normality |
|---|---|---|---|---|
| GFP-GluN3A WT | 610 | 0.989 | $p < 0.001$ | failed |
| GFP-GluN3A C185S-C419S | 699 | 0.836 | $p < 0.001$ | failed |
| GFP-GluN3A C270S-C330S | 609 | 0.889 | $p < 0.001$ | failed |
| GFP-GluN3A C537S-C575S | 537 | 0.898 | $p < 0.001$ | failed |
| GFP-GluN3A C543S-C576S | 426 | 0.873 | $p < 0.001$ | failed |
| GFP-GluN3A C859S-C913S | 687 | 0.986 | $p < 0.001$ | failed |

**Table S11B. Statistical analysis of the Fig. 7B dataset**

| Comparison | Q | *p*-value | Significant |
|---|---|---|---|
| GFP-GluN3A WT vs. C185S-C419S | 38.683 | $p < 0.001$ | yes |
| GFP-GluN3A WT vs. C270S-C330S | 33.099 | $p < 0.001$ | yes |
| GFP-GluN3A WT vs. C537S-C575S | 22.769 | $p < 0.001$ | yes |
| GFP-GluN3A WT vs. C543S-C576S | 18.169 | $p < 0.001$ | yes |
| GFP-GluN3A WT vs. C859S-C913S | 1.683 | 0.462 | no |

*Kruskal–Wallis one-way ANOVA on ranks, $H = 2614.639$, $df = 5$, $p < 0.001$; Dunn's post hoc test mutant NMDARs versus WT.*

**Table S12A. Shapiro–Wilk normality test for the Fig. 8B dataset**

| Time point | n | Shapiro–Wilk W | *p*-value | Normality |
|---|---|---|---|---|
| ARIAD-GluN3A 0 min | 32 | 0.960 | $p = 0.279$ | passed |
| ARIAD-GluN3A 30 min | 39 | 0.977 | $p = 0.606$ | passed |
| ARIAD-GluN3A 60 min | 32 | 0.964 | $p = 0.360$ | passed |
| ARIAD-GluN3A 90 min | 39 | 0.936 | $p = 0.028$ | failed |
| ARIAD-GluN3A 120 min | 40 | 0.939 | $p = 0.032$ | failed |
| ARIAD-GluN3A 180 min | 40 | 0.949 | $p = 0.072$ | passed |

**Table S12B. Statistical analysis of the Fig. 8B dataset**

| Comparison | Q | *p*-value | Significant |
|---|---|---|---|
| ARIAD-GluN3A 180 min vs. 0 min | 10.026 | $p < 0.001$ | yes |
| ARIAD-GluN3A 180 min vs. 30 min | 7.780 | $p < 0.001$ | yes |
| ARIAD-GluN3A 180 min vs. 60 min | 3.324 | $p = 0.004$ | yes |

| | | | |
|---|---|---|---|
| ARIAD-GluN3A 180 min vs. 90 min | 3.035 | $p = 0.012$ | yes |
| ARIAD-GluN3A 180 min vs. 120 min | 0.367 | $p = 1.000$ | no |

*Kruskal–Wallis one-way ANOVA on ranks, $H = 159.508$, $df = 5$, $p < 0.001$; Dunn's post hoc test.*

**Table S13A. Two-way ANOVA for the Fig. 8D dataset**

| Source | Sum Sq. | d.f. | Mean Sq. | F | Prob>F |
|---|---|---|---|---|---|
| Subunit | 81.076 | 5 | 16.2152 | 169.13 | 4.98447e-124 |
| AL | 15.652 | 1 | 15.652 | 163.26 | 2.91522e-34 |
| Subunit x AL | 26.312 | 5 | 5.2624 | 54.89 | 2.55199e-49 |
| Error | 79.669 | 831 | 0.0959 | | |
| Total | 223.121 | 842 | | | |

**Table S13B. Two-way ANOVA for the Fig. 8D dataset - comparison with WT under +AL conditions**

| Comparison | Lower limit | A-B | Upper limit | $p$-value | Significant |
|---|---|---|---|---|---|
| GFP-GluN3A WT vs. C185S-C419S | 0.881 | 1.032 | 1.183 | $p < 0.001$ | yes |
| GFP-GluN3A WT vs. C270S-C330S | 0.925 | 1.094 | 1.264 | $p < 0.001$ | yes |
| GFP-GluN3A WT vs. C537S-C575S | 0.774 | 0.940 | 1.106 | $p < 0.001$ | yes |
| GFP-GluN3A WT vs. C543S-C576S | 0.806 | 0.971 | 1.136 | $p < 0.001$ | yes |
| GFP-GluN3A WT vs. C859S-C913S | -0.105 | 0.048 | 0.202 | $p = 1.000$ | no |

**Table S13C. Two-way ANOVA for the Fig. 8D dataset - AL addition comparison (+AL vs. -AL)**

| Comparison | Lower limit | A-B | Upper limit | $p$-value | Significant |
|---|---|---|---|---|---|
| GFP-GluN3A WT +AL vs. -AL | 0.695 | 0.857 | 1.020 | $p < 0.001$ | yes |
| GFP-GluN3A C185S-C419S +AL vs. -AL | -0.215 | -0.043 | 0.128 | $p = 1.000$ | no |
| GFP-GluN3A C270S-C330S +AL vs. -AL | -0.144 | 0.045 | 0.234 | $p = 1.000$ | no |
| GFP-GluN3A C537S-C575S +AL vs. -AL | -0.065 | 0.126 | 0.318 | $p = 1.000$ | no |
| GFP-GluN3A C543S-C576S +AL vs. -AL | -0.149 | 0.052 | 0.252 | $p = 1.000$ | no |
| GFP-GluN3A C859S-C913S +AL vs. -AL | 0.469 | 0.634 | 0.799 | $p < 0.001$ | yes |

**Table S14A. Two-way ANOVA for the Fig. 8F dataset**

| Source | Sum Sq. | d.f. | Mean Sq. | F | Prob>F |
|---|---|---|---|---|---|
| Subunit | 0.07475 | 5 | 0.01495 | 7.37 | $p < 0.001$ |
| AL | 0.15775 | 1 | 0.15775 | 77.80 | $p < 0.001$ |
| Subunit x AL | 0.17289 | 5 | 0.03458 | 17.05 | $p < 0.001$ |
| Error | 1.09296 | 539 | 0.00203 | | |
| Total | 1.54454 | 550 | | | |

**Table S14B. Two-way ANOVA for the Fig. 8F dataset - comparison with WT under +AL conditions**

| Comparison | Lower limit | A-B | Upper limit | $p$-value | Significant |
|---|---|---|---|---|---|
| GFP-GluN3A WT vs. C185S-C419S | 0.038 | 0.070 | 0.103 | $p < 0.001$ | yes |
| GFP-GluN3A WT vs. C270S-C330S | 0.035 | 0.064 | 0.093 | $p < 0.001$ | yes |
| GFP-GluN3A WT vs. C537S-C575S | 0.028 | 0.061 | 0.094 | $p < 0.001$ | yes |
| GFP-GluN3A WT vs. C543S-C576S | 0.025 | 0.055 | 0.084 | $p < 0.001$ | yes |
| GFP-GluN3A WT vs. C859S-C913S | -0.010 | 0.019 | 0.049 | $p = 1.000$ | no |

**Table S14C. Two-way ANOVA for the Fig. 8F dataset - AL addition comparison (+AL vs. -AL)**

| Comparison | Lower limit | A-B | Upper limit | $p$-value | Significant |
|---|---|---|---|---|---|
| GFP-GluN3A WT +AL vs. -AL | 0.061 | 0.089 | 0.117 | $p < 0.001$ | yes |
| GFP-GluN3A C185S-C419S +AL vs. -AL | -0.018 | 0.016 | 0.050 | $p = 1.000$ | no |
| GFP-GluN3A C270S-C330S +AL vs. -AL | -0.011 | 0.021 | 0.053 | $p = 1.000$ | no |
| GFP-GluN3A C537S-C575S +AL vs. -AL | -0.035 | -0.000 | 0.034 | $p = 1.000$ | no |
| GFP-GluN3A C543S-C576S +AL vs. -AL | -0.027 | 0.007 | 0.040 | $p = 1.000$ | no |
| GFP-GluN3A C859S-C913S +AL vs. -AL | 0.042 | 0.073 | 0.105 | $p < 0.001$ | yes |

### Table S15A. Statistical analysis of mushroom spines (Fig. 8H dataset)

#### ANOVA

| Source | Sum Sq. | d.f. | F | $p$-value |
| --- | --- | --- | --- | --- |
| C(DNA_type) | 0.159694 | 3.0 | 4.228181 | 0.009019 |
| Residual | 0.730198 | 58.0 | | |

#### Post hoc Tukey's HSD

| Group 1 | Group 2 | Mean diff. | $p$-adj | Lower | Upper | Reject |
| --- | --- | --- | --- | --- | --- | --- |
| GluN3A C185 | GluN3A C270 | -0.0075 | 0.9977 | -0.1142 | 0.0991 | False |
| GluN3A C185 | GluN3A WT | -0.1215 | 0.0194 | -0.2282 | -0.0149 | True |
| GluN3A C185 | mCherry | -0.0024 | 0.9999 | -0.1073 | 0.1026 | False |
| GluN3A C270 | GluN3A WT | -0.114 | 0.0355 | -0.2224 | -0.0056 | True |
| GluN3A C270 | mCherry | 0.0052 | 0.9992 | -0.1015 | 0.1118 | False |
| GluN3A WT | mCherry | 0.1192 | 0.0227 | 0.0125 | 0.2258 | True |

### Table S15B. Statistical analysis of stubby spines (Fig. 8H dataset)

#### ANOVA

| Source | Sum Sq. | d.f. | F | $p$-value |
| --- | --- | --- | --- | --- |
| C(DNA_type) | 0.175004 | 3.0 | 5.136003 | 0.003222 |
| Residual | 0.658762 | 58.0 | | |

#### Post hoc Tukey's HSD

| Group 1 | Group 2 | Mean diff. | $p$-adj | Lower | Upper | Reject |
| --- | --- | --- | --- | --- | --- | --- |
| GluN3A C185 | GluN3A C270 | 0.0384 | 0.7487 | -0.0629 | 0.1397 | False |
| GluN3A C185 | GluN3A WT | -0.106 | 0.037 | -0.2073 | -0.0047 | True |
| GluN3A C185 | mCherry | 0.0018 | 1.0 | -0.0978 | 0.1015 | False |
| GluN3A C270 | GluN3A WT | -0.1444 | 0.0026 | -0.2473 | -0.0414 | True |
| GluN3A C270 | mCherry | -0.0366 | 0.7754 | -0.1379 | 0.0647 | False |
| GluN3A WT | mCherry | 0.1078 | 0.0328 | 0.0065 | 0.2091 | True |

### Table S15C. Statistical analysis of filopodia (Fig. 8H dataset)

#### ANOVA

| Source | Sum Sq. | d.f. | F | $p$-value |
|---|---|---|---|---|
| C(DNA_type) | 0.113729 | 3.0 | 5.05319 | 0.003535 |
| Residual | 0.435124 | 58.0 | | |

#### Post hoc Tukey's HSD

| Group 1 | Group 2 | Mean diff. | $p$-adj | Lower | Upper | Reject |
|---|---|---|---|---|---|---|
| GluN3A C185 | GluN3A C270 | 0.023 | 0.8811 | -0.0594 | 0.1053 | False |
| GluN3A C185 | GluN3A WT | 0.1103 | 0.0043 | 0.0279 | 0.1926 | True |
| GluN3A C185 | mCherry | 0.014 | 0.9677 | -0.067 | 0.095 | False |
| GluN3A C270 | GluN3A WT | 0.0873 | 0.0377 | 0.0036 | 0.1709 | True |
| GluN3A C270 | mCherry | -0.0089 | 0.9916 | -0.0913 | 0.0734 | False |
| GluN3A WT | mCherry | -0.0962 | 0.0158 | -0.1786 | -0.0139 | True |

### Table S15D. Statistical analysis of thin spines (Fig. 8H dataset)

#### ANOVA

| Source | Sum Sq. | d.f. | F | $p$-value |
|---|---|---|---|---|
| C(DNA_type) | 0.243378 | 3.0 | 8.544429 | 0.000087 |
| Residual | 0.550688 | 58.0 | | |

#### Post hoc Tukey's HSD

| Group 1 | Group 2 | Mean diff. | $p$-adj | Lower | Upper | Reject |
|---|---|---|---|---|---|---|
| GluN3A C185 | GluN3A C270 | -0.0554 | 0.3966 | -0.148 | 0.0372 | False |
| GluN3A C185 | GluN3A WT | 0.1157 | 0.0087 | 0.0231 | 0.2083 | True |
| GluN3A C185 | mCherry | -0.015 | 0.9719 | -0.1062 | 0.0761 | False |
| GluN3A C270 | GluN3A WT | 0.1711 | 0.0001 | 0.077 | 0.2652 | True |
| GluN3A C270 | mCherry | 0.0404 | 0.6588 | -0.0523 | 0.133 | False |
| GluN3A WT | mCherry | -0.1307 | 0.0024 | -0.2234 | -0.0381 | True |

### Patch-clamp datasets

**Table S16A. Shapiro–Wilk normality tests for L-glutamate $EC_{50}$ datasets reported in Table 1**

| Receptor construct | Shapiro–Wilk W | *p*-value | Normality |
|---|---|---|---|
| GluN1-4a/GFP-GluN2A | 0.838 | 0.189 | passed |
| GluN1-4a/GFP-GluN2A C87S-C320S | 0.970 | 0.891 | passed |
| GluN1-4a/GFP-GluN2A C429S-C455S | 0.799 | 0.079 | passed |
| GluN1-4a/GFP-GluN2A C745S-C800S | 0.848 | 0.187 | passed |
| GluN1-4a/GFP-GluN2B | 0.857 | 0.178 | passed |
| GluN1-4a/GFP-GluN2B C86S-C321S | 0.925 | 0.561 | passed |
| GluN1-4a/GFP-GluN2B C746S-C801S | 0.881 | 0.314 | passed |
| GluN1-4a/GluN2A | 0.837 | 0.071 | passed |
| GluN1-4a/GluN2A C87S-C320S | 0.920 | 0.540 | passed |
| GluN1-4a/GluN2A C429S-C455S | 0.834 | 0.150 | passed |
| GluN1-4a/GluN2A C745S-C800S | 0.930 | 0.550 | passed |
| GluN1-4a/GluN2B | 0.965 | 0.846 | passed |
| GluN1-4a/GluN2B C86S-C321S | 0.946 | 0.706 | passed |
| GluN1-4a/GluN2B C746S-C801S | 0.959 | 0.811 | passed |

**Table S16B. Statistical comparison of tagged and untagged constructs for L-glutamate $EC_{50}$ values reported in Table 1**

| Variant (GFP vs. untagged) | t | d.f. | *p*-value |
|---|---|---|---|
| GluN2A WT | 0.435 | 10 | 0.672 |
| GluN2A C87S-C320S | -0.455 | 8 | 0.661 |
| GluN2A C429S-C455S | 1.237 | 8 | 0.251 |
| GluN2A C745S-C800S | -1.192 | 10 | 0.260 |
| GluN2B WT | 1.343 | 13 | 0.202 |
| GluN2B C86S-C321S | -0.371 | 9 | 0.719 |
| GluN2B C746S-C801S | 0.63 | 9 | 0.544 |

*Two-tailed unpaired Student's t-tests comparing L-glutamate $EC_{50}$ values between GFP-tagged and corresponding untagged WT and mutant GluN1/GluN2A and GluN1/GluN2B receptors expressed in HEK293T cells.*

**Table S16C. One-way ANOVA analysis of L-glutamate $EC_{50}$ values reported in Table 1**

| Receptor series | Groups included | F | d.f. | *p-value* |
|---|---|---|---|---|
| GluN1-4a/GFP-GluN2A | WT, C87S-C320S, C429S-C455S, C745S-C800S | 32.131 | 3, 16 | $p < 0.001$ |
| GluN1-4a/GluN2A | WT, C87S-C320S, C429S-C455S, C745S-C800S | 19.204 | 3, 20 | $p < 0.001$ |
| GluN1-4a/GFP-GluN2B | WT, C86S-C321S, C746S-C801S | 10.456 | 2, 13 | $p = 0.002$ |
| GluN1-4a/GluN2B | WT, C86S-C321S, C746S-C801S | 13.537 | 2, 18 | $p < 0.001$ |

*WT and mutant receptors were analyzed separately for GFP-tagged and untagged GluN2A- and GluN2B-containing NMDARs using one-way ANOVA.*

**Table S16D. Tukey's post hoc comparisons for L-glutamate $EC_{50}$ values reported in Table 1**

| Receptor series | Mutant vs. WT | *p*-value |
|---|---|---|
| GluN1-4a/GFP-GluN2A | C87S-C320S vs. WT | $p < 0.001$ |
| GluN1-4a/GFP-GluN2A | C429S-C455S vs. WT | $p < 0.001$ |
| GluN1-4a/GFP-GluN2A | C745S-C800S vs. WT | $p = 0.846$ |
| GluN1-4a/GluN2A | C87S-C320S vs. WT | $p < 0.001$ |

| | | |
|---|---|---|
| GluN1-4a/GluN2A | C429S-C455S vs. WT | $p = 0.004$ |
| GluN1-4a/GluN2A | C745S-C800S vs. WT | $p = 0.999$ |
| GluN1-4a/GFP-GluN2B | C86S-C321S vs. WT | $p = 0.522$ |
| GluN1-4a/GFP-GluN2B | C746S-C801S vs. WT | $p = 0.0113$ |
| GluN1-4a/GluN2B | C86S-C321S vs. WT | $p = 0.990$ |
| GluN1-4a/GluN2B | C746S-C801S vs. WT | $p < 0.001$ |

*Tukey's post hoc multiple-comparison tests were performed following one-way ANOVA. Only comparisons of each mutant with the corresponding WT receptor are shown.*

**Table S17A. Shapiro–Wilk normality tests for glycine $EC_{50}$ datasets reported in Table 2**

| Receptor construct | Shapiro–Wilk W | $p$-value | Normality |
|---|---|---|---|
| GluN1-4a/GFP-GluN2A | 0.886 | 0.366 | passed |
| GluN1-4a/GFP-GluN2A C87S-C320S | 0.900 | 0.374 | passed |
| GluN1-4a/GFP-GluN2A C429S-C455S | 0.975 | 0.908 | passed |
| GluN1-4a/GFP-GluN2A C745S-C800S | 0.823 | 0.124 | passed |
| GluN1-4a/GFP-GluN2B | 0.884 | 0.356 | passed |
| GluN1-4a/GFP-GluN2B C86S-C321S | 0.916 | 0.502 | passed |
| GluN1-4a/GFP-GluN2B C746S-C801S | 0.939 | 0.659 | passed |
| GluN1-4a/GluN2A | 0.951 | 0.725 | passed |
| GluN1-4a/GluN2A C87S-C320S | 0.775 | 0.064 | passed |
| GluN1-4a/GluN2A C429S-C455S | 0.899 | 0.426 | passed |
| GluN1-4a/GluN2A C745S-C800S | 0.989 | 0.977 | passed |
| GluN1-4a/GluN2B | 0.991 | 0.981 | passed |
| GluN1-4a/GluN2B C86S-C321S | 0.872 | 0.276 | passed |
| GluN1-4a/GluN2B C746S-C801S | 0.897 | 0.354 | passed |

**Table S17B. Statistical comparison of tagged and untagged constructs for glycine $EC_{50}$ values reported in Table 2**

| Variant (GFP-tagged vs. untagged) | t | d.f. | $p$-value |
|---|---|---|---|
| GluN2A WT | 2.039 | 6 | 0.087 |
| GluN2A C87S-C320S | -2.293 | 8 | 0.051 |
| GluN2A C429S-C455S | 0.030 | 7 | 0.977 |
| GluN2A C745S-C800S | 0.289 | 8 | 0.780 |
| GluN2B WT | -0.490 | 7 | 0.639 |
| GluN2B C86S-C321S | 1.408 | 8 | 0.196 |
| GluN2B C746S-C801S | 2.092 | 9 | 0.066 |

*Two-tailed unpaired Student's t-tests comparing glycine $EC_{50}$ values between GFP-tagged and corresponding untagged WT and mutant GluN1/GluN2A and GluN1/GluN2B receptors expressed in HEK293T cells.*

**Table S17C. One-way ANOVA analysis of glycine $EC_{50}$ values reported in Table 2**

| Receptor series | Groups included | F | d.f. | $p$-value |
|---|---|---|---|---|
| GluN1-4a/GFP-GluN2A | WT, C87S-C320S, C429S-C455S, C745S-C800S | 22.277 | 3, 16 | $p < 0.001$ |
| GluN1-4a/GluN2A | WT, C87S-C320S, C429S-C455S, C745S-C800S | 10.554 | 3, 13 | $p < 0.001$ |
| GluN1-4a/GFP-GluN2B | WT, C86S-C321S, C746S-C801S | 6.127 | 2, 11 | $p = 0.0163$ |
| GluN1-4a/GluN2B | WT, C86S-C321S, C746S-C801S | 18.344 | 2, 13 | $p < 0.001$ |

*WT and mutant receptors were analyzed separately for GFP-tagged and untagged GluN2A- and GluN2B-containing NMDARs using one-way ANOVA.*

**Table S17D. Tukey's post hoc comparisons for glycine $EC_{50}$ values reported in Table 2**

| Receptor series | Mutant vs. corresponding WT | *p*-value |
| --- | --- | --- |
| GluN1-4a/GFP-GluN2A | C87S-C320S vs. WT | 0.857 |
| | C429S-C455S vs. WT | 0.001 |
| | C745S-C800S vs. WT | 0.178 |
| GluN1-4a/GluN2A | C87S-C320S vs. WT | 0.213 |
| | C429S-C455S vs. WT | 0.006 |
| | C745S-C800S vs. WT | 0.801 |
| GluN1-4a/GFP-GluN2B | C86S-C321S vs. WT | 0.015 |
| | C746S-C801S vs. WT | 0.494 |
| GluN1-4a/GluN2B | C86S-C321S vs. WT | $p < 0.001$ |
| | C746S-C801S vs. WT | 0.792 |

*Tukey's post hoc multiple-comparison tests were performed following separate one-way ANOVAs for GFP-tagged and untagged GluN2A- and GluN2B-containing receptors. Only comparisons of each mutant with the corresponding WT receptor are shown.*

**Table S18A. Shapiro–Wilk normality tests for $\tau_{\text{on-MK-801}}$ datasets reported in Table 3**

| Receptor construct | Shapiro–Wilk W | *p*-value | Normality |
| --- | --- | --- | --- |
| GluN1-4a/GFP-GluN2A | 0.805 | 0.089 | passed |
| GluN1-4a/GFP-GluN2A C87S-C320S | 0.926 | 0.566 | passed |
| GluN1-4a/GFP-GluN2A C429S-C455S | 0.851 | 0.161 | passed |
| GluN1-4a/GFP-GluN2A C745S-C800S | 0.937 | 0.636 | passed |
| GluN1-4a/GFP-GluN2B | 0.971 | 0.845 | passed |
| GluN1-4a/GFP-GluN2B C86S-C321S | 0.689 | 0.007 | failed |
| GluN1-4a/GFP-GluN2B C746S-C801S | 0.996 | 0.995 | passed |
| GluN1-4a/GluN2A | 0.695 | 0.009 | failed |
| GluN1-4a/GluN2A C87S-C320S | 0.869 | 0.294 | passed |
| GluN1-4a/GluN2A C429S-C455S | 0.898 | 0.399 | passed |
| GluN1-4a/GluN2A C745S-C800S | 0.785 | 0.078 | passed |
| GluN1-4a/GluN2B | 0.94 | 0.668 | passed |
| GluN1-4a/GluN2B C86S-C321S | 0.965 | 0.643 | passed |
| GluN1-4a/GluN2B C746S-C801S | 0.998 | 0.906 | passed |

*Normality of individual electrophysiological datasets was assessed using the Shapiro–Wilk test. Significant deviations from normality were observed for GluN1-4a/GFP-GluN2B C86S-C321S ($p = 0.007$) and GluN1-4a/GluN2A ($p = 0.009$). Normality assumptions for subsequent statistical comparisons were additionally assessed within the corresponding analyses.*

**Table S18B. Statistical comparison of $\tau_{\text{on-MK-801}}$ values between GFP-tagged and corresponding untagged receptor constructs reported in Table 3**

| Variant (GFP-tagged vs. untagged) | Test statistic | d.f. | *p*-value |
| --- | --- | --- | --- |
| GluN2A WT | t = 0.222 | 8 | 0.830 |
| GluN2A C87S-C320S | t = 0.229 | 7 | 0.825 |
| GluN2A C429S-C455S | t = -0.597 | 9 | 0.5652 |
| GluN2A C745S-C800S | t = 0.943 | 6 | 0.382 |
| GluN2B WT | t = 1.879 | 7 | 0.102 |

| | | | |
|---|---|---|---|
| GluN2B C86S-C321S | U = 3.000 | — | 0.250 |
| GluN2B C746S-C801S | t = -1.307 | 6 | 0.239 |

*For the WT GluN2A comparison, the data passed the Shapiro–Wilk normality test ($p = 0.250$) and were analyzed using a two-tailed unpaired Student's t-test. The GluN2B C86S-C321S comparison showed a significant deviation from normality ($p = 0.015$) and was therefore analyzed using a two-tailed Mann–Whitney rank-sum test.*

**Table S18C. Statistical analysis of $\tau_{on\text{-}MK\text{-}801}$ values reported in Table 3**

| Receptor series | Groups included | Test | Statistic | d.f. | *p*-value |
|---|---|---|---|---|---|
| GluN1-4a/GFP-GluN2A | WT, C87S-C320S, C429S-C455S, C745S-C800S | One-way ANOVA | F = 8.072 | 3, 16 | $p = 0.002$ |
| GluN1-4a/GFP-GluN2B | WT, C86S-C321S, C746S-C801S | Kruskal–Wallis ANOVA on ranks | H = 9.926 | 2 | $p < 0.001$ |
| GluN1-4a/GluN2A | WT, C87S-C320S, C429S-C455S, C745S-C800S | One-way ANOVA | F = 51.463 | 3, 14 | $p < 0.001$ |
| GluN1-4a/GluN2B | WT, C86S-C321S, C746S-C801S | One-way ANOVA | F = 27.260 | 2, 8 | $p < 0.001$ |

*WT and mutant receptors were analyzed separately for GFP-tagged and untagged GluN2A- and GluN2B-containing NMDARs using one-way ANOVA or Kruskal–Wallis one-way ANOVA on ranks, as appropriate based on data normality.*

**Table S18D. Post hoc comparisons of $\tau_{on\text{-}MK\text{-}801}$ values reported in Table 3**

| Receptor series | Comparison | Post hoc test | *p-value* |
|---|---|---|---|
| GluN1-4a/GFP-GluN2A | WT vs C87S-C320S | Tukey's | $p = 0.036$ |
| | WT vs C429S-C455S | Tukey's | $p = 0.005$ |
| | WT vs C745S-C800S | Tukey's | $p = 0.002$ |
| GluN1-4a/GFP-GluN2B | WT vs C86S-C321S | Dunn's | $p = 1.000$ |
| | WT vs C746S-C801S | Dunn's | $p = 0.007$ |
| GluN1-4a/GluN2A | WT vs C87S-C320S | Tukey's | $p < 0.001$ |
| | WT vs C429S-C455S | Tukey's | $p < 0.001$ |
| | WT vs C745S-C800S | Tukey's | $p < 0.001$ |
| GluN1-4a/GluN2B | WT vs C86S-C321S | Tukey's | $p = 0.197$ |
| | WT vs C746S-C801S | Tukey's | $p < 0.001$ |

*Tukey's or Dunn's post hoc multiple-comparison tests were performed as appropriate. Only comparisons of each mutant with the corresponding WT receptor are shown.*

**Table S18E. Shapiro–Wilk normality tests for $P_o$ datasets reported in Table 3**

| Receptor construct | Shapiro–Wilk W | *p-value* | Normality |
|---|---|---|---|
| GluN1-4a/GFP-GluN2A | 0.893 | 0.374 | passed |
| GluN1-4a/GFP-GluN2A C87S-C320S | 0.991 | 0.981 | passed |
| GluN1-4a/GFP-GluN2A C429S-C455S | 0.924 | 0.534 | passed |
| GluN1-4a/GFP-GluN2A C745S-C800S | 0.872 | 0.305 | passed |
| GluN1-4a/GFP-GluN2B | 0.84 | 0.195 | passed |
| GluN1-4a/GFP-GluN2B C86S-C321S | 0.771 | 0.046 | failed |
| GluN1-4a/GFP-GluN2B C746S-C801S | 0.976 | 0.879 | passed |

*Normality of individual $P_o$ datasets was assessed using the Shapiro–Wilk test. A significant deviation from normality was observed only for GluN1-4a/GFP-GluN2B C86S-C321S ($p = 0.046$).*

**Table S18F. Statistical analysis of $P_o$ values reported in Table 3**

| Receptor series | Groups included | Test | Statistic | d.f. | *p*-value |
|---|---|---|---|---|---|
| GluN1-4a/GFP-GluN2A | WT, C87S-C320S, C429S-C455S, C745S-C800S | One-way ANOVA | $F = 24.061$ | 3, 16 | $p < 0.001$ |
| GluN1-4a/GFP-GluN2B | WT, C86S-C321S, C746S-C801S | Kruskal–Wallis ANOVA on ranks | $H = 9.093$ | 2 | $p = 0.001$ |

*WT and mutant GFP-tagged GluN2A- and GluN2B-containing NMDARs were analyzed using one-way ANOVA or Kruskal–Wallis one-way ANOVA on ranks, as appropriate based on data normality.*

**Table S18G. Post hoc comparisons of $P_o$ values reported in Table 3**

| Receptor series | Comparison | Post hoc test | *p*-value |
|---|---|---|---|
| GluN1-4a/GFP-GluN2A | WT vs C87S-C320S | Tukey's | $p = 0.058$ |
| | WT vs C429S-C455S | Tukey's | $p < 0.001$ |
| | WT vs C745S-C800S | Tukey's | $p < 0.001$ |
| GluN1-4a/GFP-GluN2B | WT vs C86S-C321S | Dunn's | $p = 0.789$ |
| | WT vs C746S-C801S | Dunn's | $p = 0.230$ |

*Tukey's or Dunn's post hoc multiple-comparison tests were performed as appropriate. Only comparisons of each mutant with the corresponding WT receptor are shown.*
